# Cell fate emergence in primate gastruloids mirrors primate embryo dynamics and enables endothelial co-development

**DOI:** 10.64898/2026.12.16.773492

**Authors:** Ignacio Rodriguez-Polo, Jesús Cantoral Rebordinos, Viktoria Holzmann, Christopher B. Cooke, Pauliine Konsa, Guanghui Tan, André Dias, Jinglei Zhai, Hongmei Wang, Li-zhong Liu, Naomi Moris

**Author notes:** These authors contributed equally (Ignacio Rodriguez-Polo, Jesús Cantoral Rebordinos).

## Abstract

How cell fate diversity arises during early embryogenesis remains a fundamental question in developmental biology, yet the complexity of the embryo makes it challenging to investigate. Here, we profile the dynamic emergence of cellular diversity in human gastruloids, finding that gastruloid composition is inherently modular; early differences between starting states leads to different cell type compositions, a bias that can be inverted by experimental modulation of the Nodal pathway. Secondly, we demonstrate that despite this sensitivity, multilineage self-organisation is broadly well conserved. By establishing a novel protocol for non-human primate (NHP) gastruloids from standardised pan-primate pluripotency conditions, we show that both human and NHP gastruloids have high concordance to their embryonic equivalents through mapping onto integrated embryonic atlases from human and macaque embryos spanning Carnegie Stages (CS) 7-13 and CS8-11, respectively. Using an embryonic spatial atlas, we identify gastruloid-equivalent cells along the whole bodyplan, except for anterior neural tissues, with modularity leading to discrete spatial regionalisation. Thirdly, we identify that this self-organised, multilineage architecture directly enables co-development and cross-tissue regulation. In primate gastruloids, endodermal cells appear to instruct neighbouring competent mesoderm via endogenous VEGF and FGF signalling to specify endothelial progenitors, which can be further expanded by signal modulation to form an early vascular plexus-like network. Together, these findings establish that modularity, self-organisation and co-development facilitate overall organisation in primate gastruloids, and highlights the tractability of this minimal system to reveal the regulatory logic of cell fate emergence in development.

## Introduction

Stem cell-based embryo models (SCBEMs) have transformed mammalian developmental biology by allowing us to experimentally explore the fundamental principles of early human development. But SCBEMs are minimal models: certain tissue types can be absent, they can lack some morphogenetic features, mirror only certain windows of development, and do not have full developmental potential^1,2^. Despite these differences with the embryo, their minimal nature has proven advantageous, by allowing an exploration of the regulatory principles and developmental logic that underpins much of the complexity observed in embryogenesis^3–5^. For example, the spatially organised emergence of multilineage cell fates even in the absence of directed exogenous signalling input has revealed how endogenous feedback and co-development acts to diversify cell fates and balance lineage proportions^6–9^. Likewise, the presence or absence of certain morphological features in SCBEMs has highlighted a decoupling of morphogenesis and patterning, leading to the identification of conditions required for their coordination^10,11^.

However, exactly how much these models can teach us about embryonic development depends to large extent on how well they compare to the *bona fide* embryo^1,5,12,13^. Rigorous benchmarking against staged embryonic references was crucial for establishing model validity in mouse SCBEMs^14–16^ and in pre-implantation human SCBEMs such as human blastoids^17^, where systematic comparisons have determined how similar - or otherwise - the cellular composition of embryo models are to the embryo^18^. But for gastrulation and post-gastrulation primate SCBEMs, equivalent benchmarking has been challenging, as embryo data at these stages is so sparse^19^. In its absence, validation has often relied on cross-species model-to-embryo comparison that, inevitably, introduces biases and confounding factors derived from different developmental timing or transcriptomic divergence between species. This leaves the developmental relevance of such models uncertain.

Over the last few years, technical advances such as improved culture methods for non-human primate (NHP) pluripotent cells^20,21^ have enabled the derivation of SCBEMs from multiple primate species under standardised conditions, opening a new axis of cross-species comparison. Likewise, access to atlases of human^22–26^ and primate post-gastrulation stage embryos^27–30^ have emerged that, for the first time, provide the reference data needed to benchmark post-gastrulation stage primate SCBEMs. Together, these advances create an opportunity to explore how well primate gastruloids resemble the embryo, both to validate whether they are a robust minimal model of development, but also, crucially, to provide the foundation on which to explore the fundamental logic of development.

Here, we use human gastruloids to investigate how multilineage diversification arises during post-gastrulation development, and benchmark these findings directly against staged human embryos. We uncovered modularity in gastruloid composition, in which subtle differences in early differentiation trajectories as cells exit pluripotency ultimately shape the morphology and cellular composition of mature gastruloids. Benchmarking against an integrated atlas combining single cell and spatial transcriptomics datasets and spanning Carnegie Stages 7-13 reveals high concordance between gastruloid and embryonic cell fates, reinforcing these models as developmentally relevant minimal models of post-gastrulation primate development. Extending this framework to NHPs, we establish a pan-primate gastruloid protocol capable of generating gastruloids from human, macaque and baboon induced pluripotent stem cell (iPSC) lines under identical conditions, with comparable correspondence of macaque gastruloids to the macaque embryo. With this foundation in place, we then ask what mechanistic insights this tractable system can reveal. Focusing on the endogenous emergence of endothelial progenitor cells in mature primate gastruloids, we show that their specification is promoted by cross-tissue signalling between the Nodal-dependent endoderm and competent neighbouring mesoderm. This suggests that primate gastruloids represent a developmentally relevant model of self-organisation that can be used to reveal underlying principles of regulatory logic during body plan formation.

## Results

### Characterising cell type emergence in human gastruloids

Human gastruloids are generated from pluripotent stem cells that, under defined conditions, self-organise along an anteroposterior axis and mirror aspects of gastrulation^31^. While characterisation of human gastruloids has investigated different aspects of their development^31–34^, it remains unclear exactly how the emergence of multiple cell fates occurs in this system. We explored this by profiling human gastruloids from 24 to 96h after aggregation from 3 cell lines, RUES2-GLR^35^, H9^36^ and H9-SBR^37^ (Figure 1a, Extended Data Figure 1a, Supplementary Video 1-2). Across the full dataset, we annotated clusters identified as late primitive streak (*TBXT, POU5F1, NANOG),* neuromesodermal progenitors (NMPs; *CDX2*, *HOXB9*, *SOX2, TBXT, NKX1-2*), presomitic mesoderm (PSM; *TBX6*, *MSGN1, DLL1, DLL3*), determination front (*RIPPLY1*, *RIPPLY2, MEOX1, FOXC2, SOX9*), somitic (*MEOX2*, *PAX3, UNCX, TCF15*), axial mesoderm (*NOTO*, *CHRD, FOXA2, SHH*), endoderm (*SOX17*, *EPCAM, TTR, PRDM1*), early mesoderm (*MESP1*, *LHX1, IRX3, OSR1*), lateral plate mesoderm (*HAND1*, *HAND2, FOXF1, ISL1*), and cardiac mesoderm (*GATA4, GATA6, TNNT2, ACTC1*; Figure 1b, Extended Data Figure 1b). We also manually annotated a subset of cells with a high gene signature enrichment score for *FLI1, TAL1, PLVAP, TIE1, PROX1, KDR* (also known as *Flk-1* or *VEGFR2 (KDR)), CD34, PECAM1, VWF, CDH5, ERG, ESAM, ECSCR, NOS3* that we denoted as endothelial cells.

**Fig. 1.**
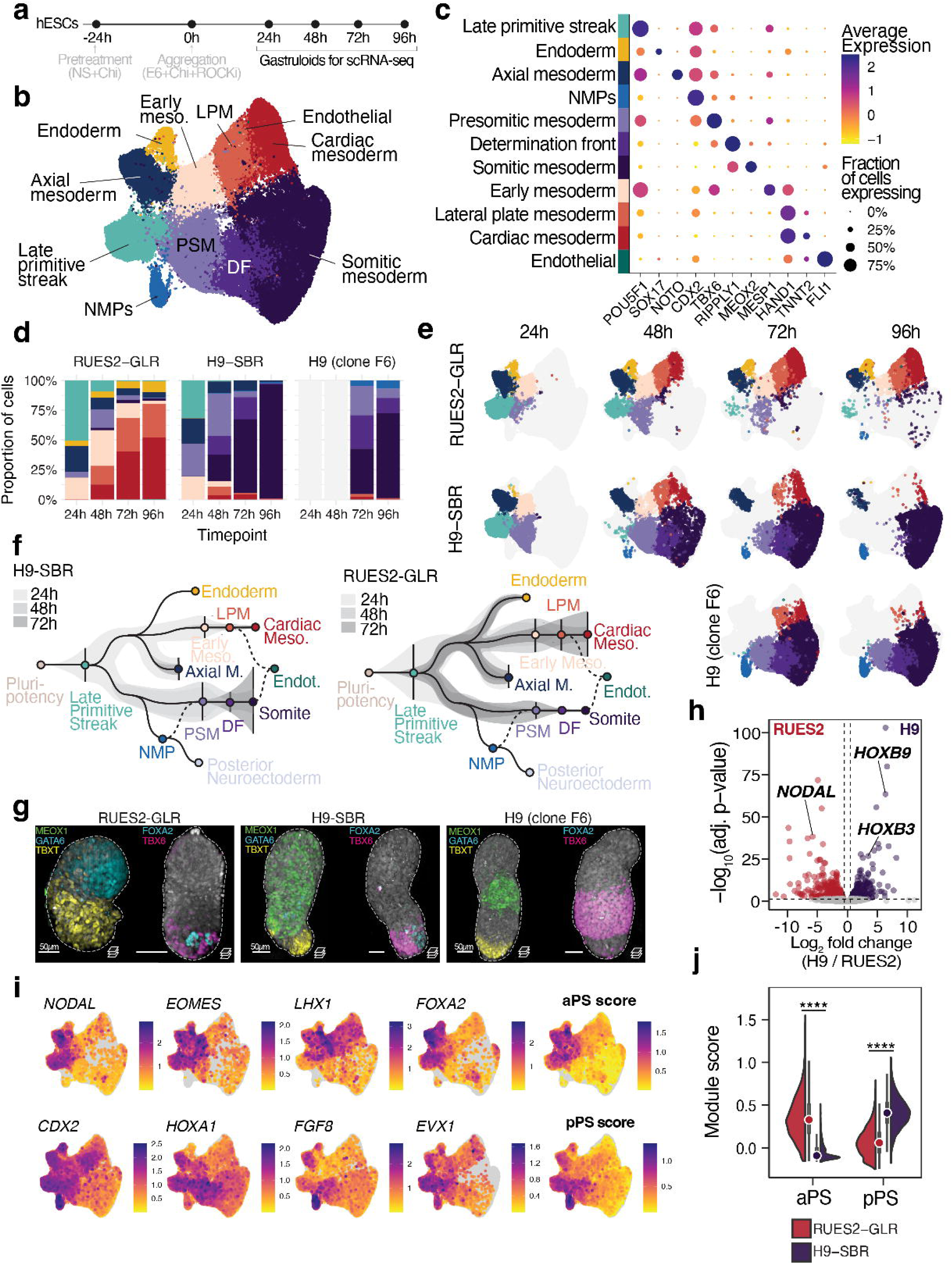
Human gastruloids show progressive diversification of cell types and modularity that mirrors anterior and posterior primitive streak derivatives. **a**, Schematic of the standard human gastruloid protocol, indicating the timepoints of sample collection for single-cell RNA sequencing. **b,** UMAP of human gastruloid single cell sequencing experiment across all timepoints (24-96h) and all lines RUES2-GLR, H9-SBR, and H9-F6. Samples were collected from 24 to 96h for RUES2-GLR and H9-SBR and at 72 and 96h for the H9-F6 cell line. **c,** Dot plot showing selected marker gene expression across all annotated clusters in the full human gastruloid transcriptomics dataset. **d,** Proportion of cells in each cell type cluster split by timepoint and cell line. Colours are the same as shown in panels b-c. **e,** UMAP of human gastruloid transcriptomics split by timepoint and cell line, showing the variability between gastruloid compositions. **f,** Schematic flow maps indicating how gastruloids from different lines (H9-SBR, left; RUES2-GLR, right) change cell state proportions over time. Black lines indicate putative relationships between cell states according to our understanding of developmental biology. Circles represent cell types present in gastruloids. Vertical lines indicate the maximum proportion of cells in a given state at any timepoint, scaled relative to each other at each timepoint (see panel d). Grey ribbons indicate putative cell flow between these states, where lighter grey indicates an earlier timepoint and darker grey indicates later timepoints. For full flow maps split by cell line and timepoint see Extended Data Figure 1. **g,** Max projected images of whole-mount immunocytochemistry of RUES2-GLR, H9-SBR, and H9 (clone F6) gastruloids at 72 h. Scale bars, 20 μm. **h,** Volcano plot showing the differential expression of genes in the late primitive streak population between the RUES2-GLR and the H9 (H9 and H9-SBR cell lines data set combined). **i**, UMAP showing the score values and normalised gene expression of the anterior (top) and posterior primitive streak gene signatures. **j**, Distribution of the anterior and posterior primitive streak gene signature in the late primitive streak population for the RUES2-GLR and H9-SBR gastruloids. The large dots represent the median, with the interquartile range represented as a vertical line. Distributions of cell scores are represented as density plots for each of the cell lines. The Wilcoxon rank-sum (Mann–Whitney) test was used to determine whether the differences in anterior/posterior scores were statistically significant. hESC, human embryonic stem cells; Chi, CHIR99021; NS, NutriStem; scRNA-seq, single-cell RNA sequencing; PT, pretreatment; h, hours; meso., mesoderm; endo., endoderm; LPM, lateral plate mesoderm; NMPs, neuromesodermal progenitors; PSM, presomitic mesoderm; DF, determination front; Endot, endothelium; Axial M, axial mesoderm; aPS, anterior primitive streak; pPS, posterior primitive streak. ****, P < 0.0001.

When we separated this data by cell lines, we noticed clear differences in cell type representation, with RUES2-GLR gastruloids generating more lateral plate mesoderm, cardiac mesoderm and endoderm, while the H9 and H9-SBR lines produced more somitic mesodermal fates and neural-biased NMPs (Figure 1c-f; Extended Data Figure 1c). This was corroborated at the protein level by antibody staining, showing an increased GATA6^+^ (cardiac mesoderm) domain in RUES2-GLR gastruloids at 72h, and a correspondingly increased MEOX1^+^ (somitic) and TBX6^+^ (pre-somitic) domains in the 72h H9-SBR and H9 gastruloids (Figure 1g). During mouse gastrulation, the split between the emergence of LPM/cardiac/endodermal and somitic fates is likely related to the regions of the mammalian embryo known as the early proximal streak or anterior primitive streak (aPS), and the later, posterior primitive streak (pPS) respectively^38–41^, which are driven largely by independent but related EOMES and TBXT networks^42–45^. Likewise, similar biases have been noted in mouse gastruloids exposed to differential Nodal signalling^46^. We therefore asked whether a similar bias is evident in human gastruloids.

Further analysis of the late primitive streak cluster across different lines revealed differential expression of genes including *HOXB3/9* in the H9 gastruloids, and *NODAL* transcripts in the RUES2-GLR gastruloids (Figure 1h). We also identified clear sub-regions within the cluster, or ‘metastates’, associated with expression of either aPS markers (*NODAL, EOMES, LHX1, FOXA2*) or pPS markers (*CDX2, HOXA1, FGF8, EVX1*), leading to significantly different module scores for the different cell lines (aPS: median values for RUES2-GLR = 0.33 vs H9-SBR = −0.09, p < 2.2 × 10⁻¹⁶; pPS: median values for RUES2-GLR = 0.06 vs H9-SBR = 0.41, p < 2.2 × 10⁻¹⁶; two-sided Wilcoxon rank-sum test; n = 3,747 and 2,923 cells; Figure 1i-j). These observations are consistent with an inherent modularity during gastrulation that is then recapitulated *in vitro*^46^.

The biases towards early aPS *versus* late pPS fates were consistently seen throughout various human PSC lines and across the different culture conditions required to generate gastruloids (RUES2-GLR and H1, aPS bias; H9 and H9-SBR, pPS bias; Extended Data Figure 2a-c; Supplementary Table 1). To rule out the possibility that these differences were dependent on minor differences in differentiation conditions (Supplementary Table 1), we generated gastruloids from H1 and H9 cells under identical culture conditions (oxygen tension and CHIR99021 (herein, Chi) concentration) and observed that the biases towards anterior (H1) or posterior (H9) primitive streak identities were maintained (Extended Data Figure 2d-e). To test whether this variability was solely due to genetic differences between lines or could also have a non-genetic component, we derived clonal lines from the H9 parental cell line, which revealed distinct differences in the morphology and elongation of gastruloids generated from individual clonal populations (Extended Data Figure 3a-d). Crucially, there was heterogeneity in the expression of somitic (MEOX1, TBX6) and cardiac (GATA6) markers in gastruloids made across the clones, with some expressing high somitic fates in elongated gastruloids (clone F6 and B6) while others were more rounded and had a higher proportion of cardiac fates (clone E6; Extended Data Figure 3e). All clones were karyotypically normal, and the differences in gastruloid formation between clones were largely stable across passages and biological replicates, suggesting that these biases are, at least in part, heritable and independent of genetic background (Extended Data Figure 3d-f). This suggests that these biases may reflect non-genetic (perhaps epigenetic) deviations, as has previously been widely discussed in the context of hPSC variability^47–49^. Similar clonal biases have been observed in mouse gastruloids^50,51^ and other PSC differentiation protocols^52,53^, implying that this heterogeneity could be a general feature of pluripotent cell culture, which becomes particularly evident in self-organising systems such as gastruloids.

To investigate the mechanism of this aPS/pPS bias further, we explored how signalling may be mediating these fate imbalances. Extensive previous research in mouse embryo development has identified graded Nodal signalling as key to mediating the aPS *versus* pPS fates^54,55^. Differences in Nodal signalling activity in early gastruloids would be consistent with our observations of differential *NODAL* mRNA expression in the late primitive streak population of aPS- and pPS-biased human gastruloids.

To test this hypothesis, we exogenously modulated Nodal signalling in early human gastruloids. We exposed pPS-biased H9 gastruloids to 12 ng/ml Activin A and treated aPS-biased H1 gastruloids with 10 µM SB431542^56^ (hereafter, SB43) to activate and inhibit Nodal signalling respectively, from −24 to 0 h of the gastruloid protocol (Extended Data Figure 2a). We observed that H9 exposure to Activin A enabled the emergence of an epithelial endodermal domain and cardiac mesoderm populations in mature 72h gastruloids (Extended Data Figure 2b). Moreover, we observed that H1 cell exposure to SB43 at −24 to 0h of the protocol enabled somitic mesoderm formation and increased elongation in 72h gastruloids when coupled with increased Chi concentration (Extended Data Figure 2c). The requirement for increased Chi concentration upon SB43 exposure has been previously described^31^ and is likely due to Nodal inhibition-induced downregulation of endogenous Wnt signalling^35^. Taken together, these results show that modulating the Nodal pathway at pretreatment can invert the gastruloid fate bias, suggestive of a Nodal-dependent aPS-to-pPS switch. Thus, initial differences in endogenous Nodal signalling pathway activation may underlie the inherent bias towards aPS- or pPS-associated lineages, and lead to the clear modularity in the emergence of fate composition over time.

### Benchmarking against an embryonic timeline

We next used a recently published human embryo dataset that implemented Chromium 10x sequencing of CS7-CS11 embryos, including 11 independent samples, to explore how gastruloid cell fate emergence compares to the dynamic development of cell fates in an embryonic context^26^. We observed clear correlation between cell types annotated in our human gastruloids and those of the corresponding human embryo (Extended Data Figure 4a-c). We thus wanted to investigate further how the timepoints and stages correlated over time.

While the standard Harmony-based dimensionality reduction approach adeptly split cell types across the atlas, temporal progression was less clearly captured, with developmental stages largely overlapping (Extended Data Figure 4d). We therefore applied a recently described method for identifying informative gene sets for downstream embedding, known as Entropy Sorted Feature Selection (ESFS^57^) which was previously used to identify rare populations during mouse pre-implantation stages of development^58^. Using this method to map the human embryo data, we were able to visualise clearer temporal dynamics across Carnegie Stages while maintaining the discrete cell type identities in a biologically informative manner (Extended Data Figure 4e-f). However, a clear gap in the allocation of gastruloid-derived cells to the CS9 stage remained (Extended Data Figure 4g), which we wanted to investigate further.

In closely reassessing the human embryonic data, we noticed that the CS9 embryo was lacking several posterior tissues, including paraxial mesoderm and PSM state (Extended Data Figure 4h). Given that these posterior tissues are highly represented in our *in vitro* gastruloids, we decided to strengthen the overall atlas by incorporating a second dataset with additional embryos that span this timeframe. For this, we used a dataset based on Xenium spatial transcriptomics of CS9, CS11 and CS12 human embryos^59^. While probe-based spatial transcriptomics techniques limit the transcriptional depth available (5,101 genes represented *versus* 28,363 in the Chromium 10x dataset) we felt that the additional replicates spanning the crucial peri-gastrulation stages would be ultimately beneficial in providing a more complete atlas given the rarity of human embryo samples at these stages. We therefore integrated the two datasets to generate a novel human embryonic atlas spanning CS7 (1 embryo), CS8 (1 embryo), CS9 (2 embryos), CS10 (2 embryos), CS11 (5 embryos) and CS12 (3 embryos) and CS13 (1 embryo; Figure 2a-b, Extended Data Figure 5).

**Fig. 2.**
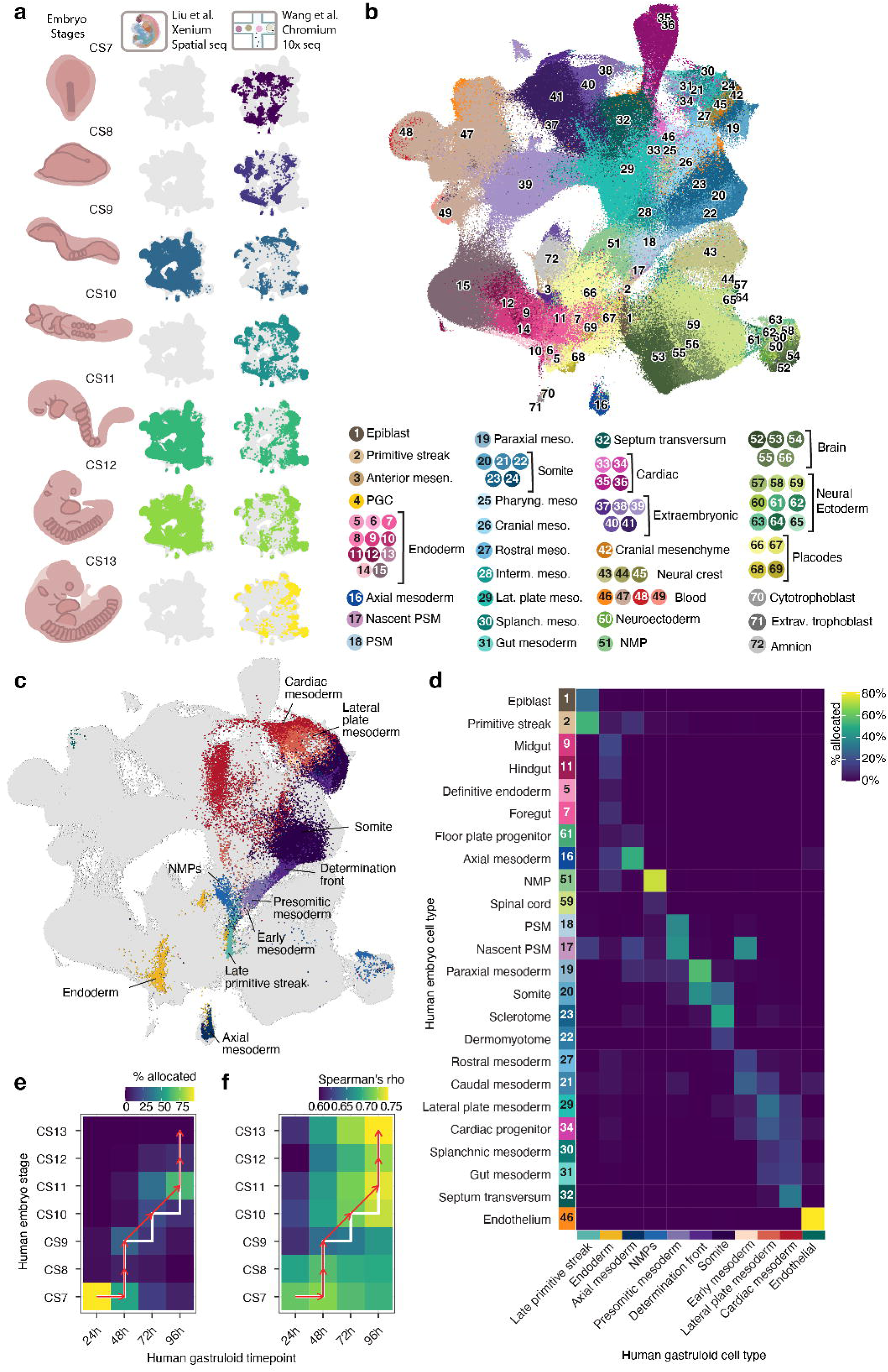
A combined human embryonic reference atlas and comparison with human gastruloid cell states. **a,** Establishment of a combined atlas, spanning Carnegie Stages (CS)7-13 (left, schematic) by combining published spatial transcriptomic (middle, UMAPs) and single cell transcriptomic (right, UMAPs) datasets. Grey dots indicate the full combined dataset, while coloured points indicate position of cells at that stage and from that dataset coloured by annotated CS staging. **b,** Combined UMAP spanning human embryonic CS7-13, coloured by cell type. A full list of cluster annotations can be found in Extended Data Figure 5. **c,** Projection of human gastruloid cells (all timepoints, all cell lines) onto the human embryonic atlas UMAP. Colour indicates gastruloid cell type annotation. **d,** Heatmap of cell allocation following label transfer comparison of human gastruloid cells onto the human embryonic atlas. **e,** *In silico* staging of human gastruloids against the human embryo over time, as determined by proportion of cell allocation. **f,** Staging of human gastruloids against the human embryo over time, as determined by pairwise correlation scoring of each gastruloid timepoint against each embryonic stage. For (**e-f)**, white lines and red arrows indicate the predicted alignment by dynamic time warping. CS, Carnegie Stage; mesen., mesendoderm; PGC, Primordial Germ Cell; PSM, Presomitic Mesoderm; meso., mesoderm; Pharyng., Pharyngeal; Interm., Intermediate; Lat., Lateral; Splanch., Splanchnic; NMP, Neuromesodermal Progenitor; Extra., Extraembryonic.

We observed good overlap between our annotated clusters and the predicted label transfer following projection in terms of cell type identity (Figure 2c-d). In particular, we saw correspondence between cell types annotated as epiblast, primitive streak, axial mesoderm, NMP, PSM, paraxial mesoderm, somite and other mesoderm subtypes (Figure 2d, Extended Data Figure 6). However, there was also an absence of other cell types in gastruloids compared to embryos. Some of these include extraembryonic and anterior neural tissues, which are known to be underrepresented in gastruloids^10,14,31,60^, while others include late stage-specific cell types that are likely reflective of an earlier state in gastruloid culture. Other tissues from equivalent stages of the embryo proper were notably absent or had minimal representation in human gastruloids, including cardiomyocytes, pharyngeal endoderm, surface ectoderm, cranial mesoderm and PGCs (Extended Data Figure 6d).

Temporally, we observed that gastruloid dynamics progressively mapped to later stages of embryo development, such that 24h gastruloids were projected primarily with the CS7 stage, 48h to the CS7 and CS9 stages, 72h gastruloids to the CS10 and CS11 stages, and 96h gastruloids mostly to the CS11 stage (Figure 2e). These stage-matching estimates were further corroborated by an independent approach using pairwise correlation comparisons, indicating that they are likely a reasonable approximation of developmental stage equivalence (Figure 2f). Overall, these data suggest that human gastruloids can indeed establish multiple lineages and cell fates that closely match their *in vivo* embryonic equivalents, spanning a CS7-CS11 stage of development with progressive maturation over time.

### Mapping of gastruloid cells to the spatial human embryo

Since human gastruloid cells showed strong temporal association with embryonic dynamics, we next wanted to further explore how the cellular composition of the *in vitro* models was spatially resolved with respect to the *in vivo* embryo. Given that the 96h human gastruloid data correlates strongly with CS11 human embryo atlas (Figure 2e), we decided to explore this timepoint spatially. Using the spatial transcriptomics data from the CS11 embryo (Figure 3a)^59^, we identified the 10 kNN nearest neighbours to each human gastruloid cell and mapped these onto the three-dimensional projection of the embryo in space. This identified 18,729 embryonic cells that matched one or more of the gastruloid cells. These cells were annotated across various tissues, with good concordance to our annotated gastruloid cell type identities (Figure 3b-d). Remarkably, we observed that gastruloid-equivalent cells were distributed throughout the human embryo bodyplan - including the tailbud, somitic tissues, notochord, heart, lateral plate mesoderm and some cranial mesoderm - with notable minimal contribution to the anterior neural (forebrain, midbrain, hindbrain) and extraembryonic connecting stalk (Figure 3b). This further validates that human gastruloids represent extensive diversity of the cell types associated with the full body axis, purely via self-organisational emergence of cell fates.

**Fig. 3.**
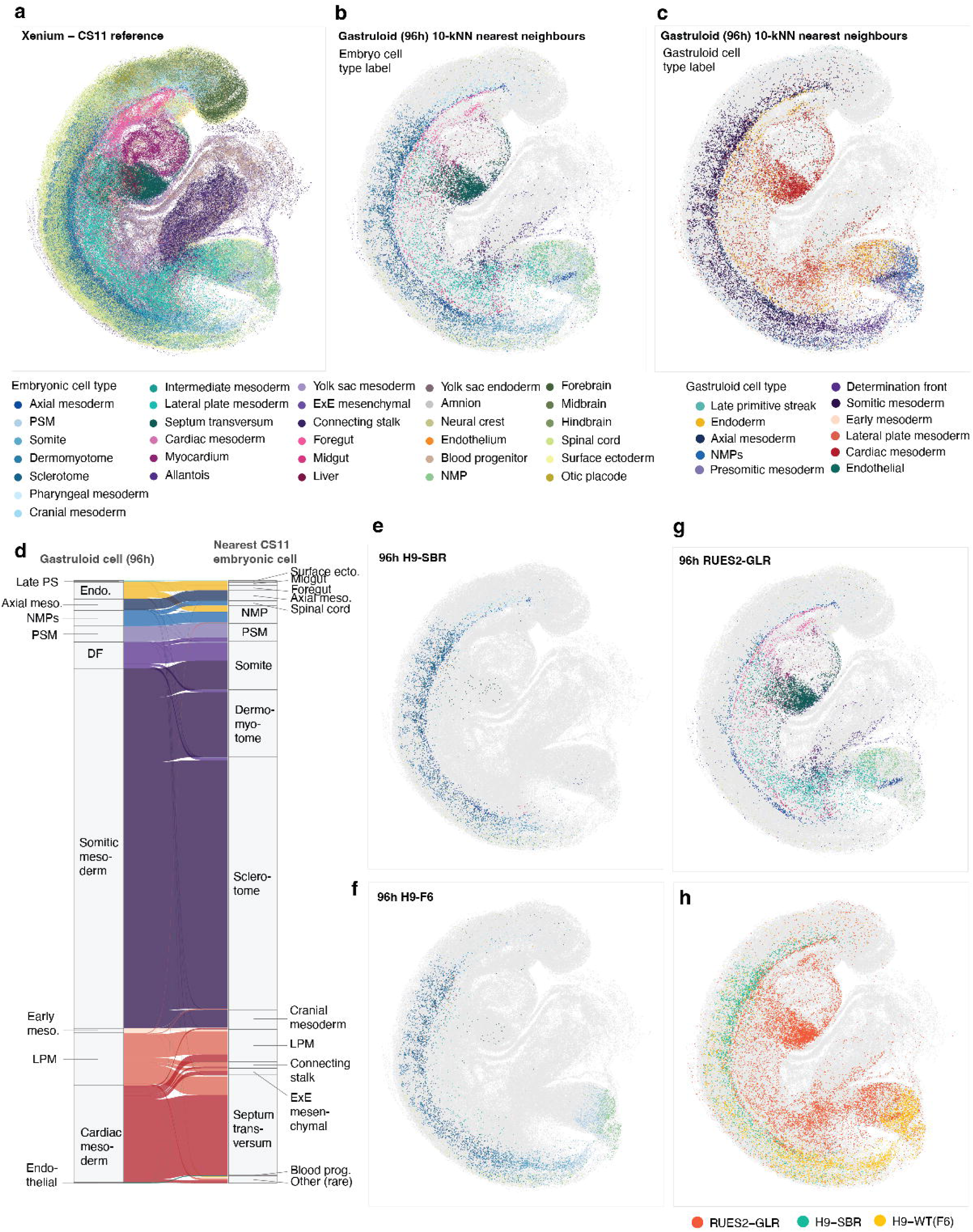
Spatial mapping of human gastruloid cells onto the human embryo. **a,** Spatial XY coordinates of transcriptomic data from the CS11 human embryo^59^. **b-c,** 10 kNN nearest neighbours of the CS11 human embryo were identified for each cell from 96h human gastruloids, and plotted in XY space. Gastruloid nearest neighbours are coloured by embryonic cell type (**b)** or annotated gastruloid cell type (**c**). Unmapped embryonic cells are displayed in light grey. **d,** Sankey plot showing concordance between gastruloid cell type labels and the embryonic cell label of the top nearest neighbour from the CS11 dataset. **e-h,** 96h human gastruloid nearest neighbours in embryonic space, split according to cell line: H9-SBR (**e**), H9-F6 (**f**), RUES2-GLR (**g**) or all three together (**h**). Colours in panels (**e-f**) correspond to embryo cell type labels, as shown in (**a**). Unmapped embryonic cells are displayed in light grey. PS Primitive Streak; PSM, Presomitic Mesodem; ExE, Extra-embryonic; NMPs, Neuromesodermal Progenitors; Endo., Endoderm; meso, mesoderm; DF, Determination Front; LPM, Lateral Plate Mesoderm; ecto, ectoderm; prog., progenitors.

Since we had observed clear biases in gastruloid composition from different stating cells, we next examined the gastruloid dataset according to the originating cell line. As predicted, we observed that the H9-SBR and H9-F6 gastruloids, which are pPS-biased, represented more dorsal fates such as the somites, neural tube and tailbud (Figure 3e-f), while RUES2-GLR gastruloids, for which we noted an aPS-bias, had cell type fates that were more ventrally located, including the cardiac, axial mesoderm and endoderm tissues (Figure 3g). This is consistent with our suggestion that early endogenous Nodal-biases might reflect modularity in the primitive streak state, that then governs regionalisation of resultant fates along the bodyplan axis (Figure 3h).

### Establishing non-human primate gastruloids

Next, we determined whether the developmental dynamics and compositional complexity that we observed in human gastruloids is consistent across primates, by establishing gastruloids from NHP pluripotent stem cells. We optimised a gastruloid protocol for use with NHP PSC lines from rhesus macaque (*Macaca mulatta*) and baboon (*Papio anubis*) iPSCs that were previously generated as transgene-free, feeder-free cell lines^20,21^. Since the original human gastruloid protocol was developed using PSCs maintained in NutriStem medium^31,61^, we first tried this media across the NHP lines. However, direct adaptation of NHP PSCs from Universal Primate Pluripotent Stem cell medium (UPPS; see Methods; Extended Data Figure 7a)^20,21^ to NutriStem resulted in spontaneous differentiation, precluding gastruloid formation. We thus developed a hybrid protocol in which PSCs were routinely maintained in UPPS medium but then transferred to NutriStem for three or four days (depending on cell confluency) immediately before aggregation. This strategy enabled robust gastruloid formation from both human ESCs (H9-SBR line) and iPSCs (iFCI023CL7), macaque iPSCs (iRh24.4 and iRh34.2 cell lines) and baboon iPSCs (iPv2.8) under equivalent differentiation conditions (Figure 4a-b, Extended Data Figure 7b, Supplementary Videos 3-4).

**Fig. 4.**
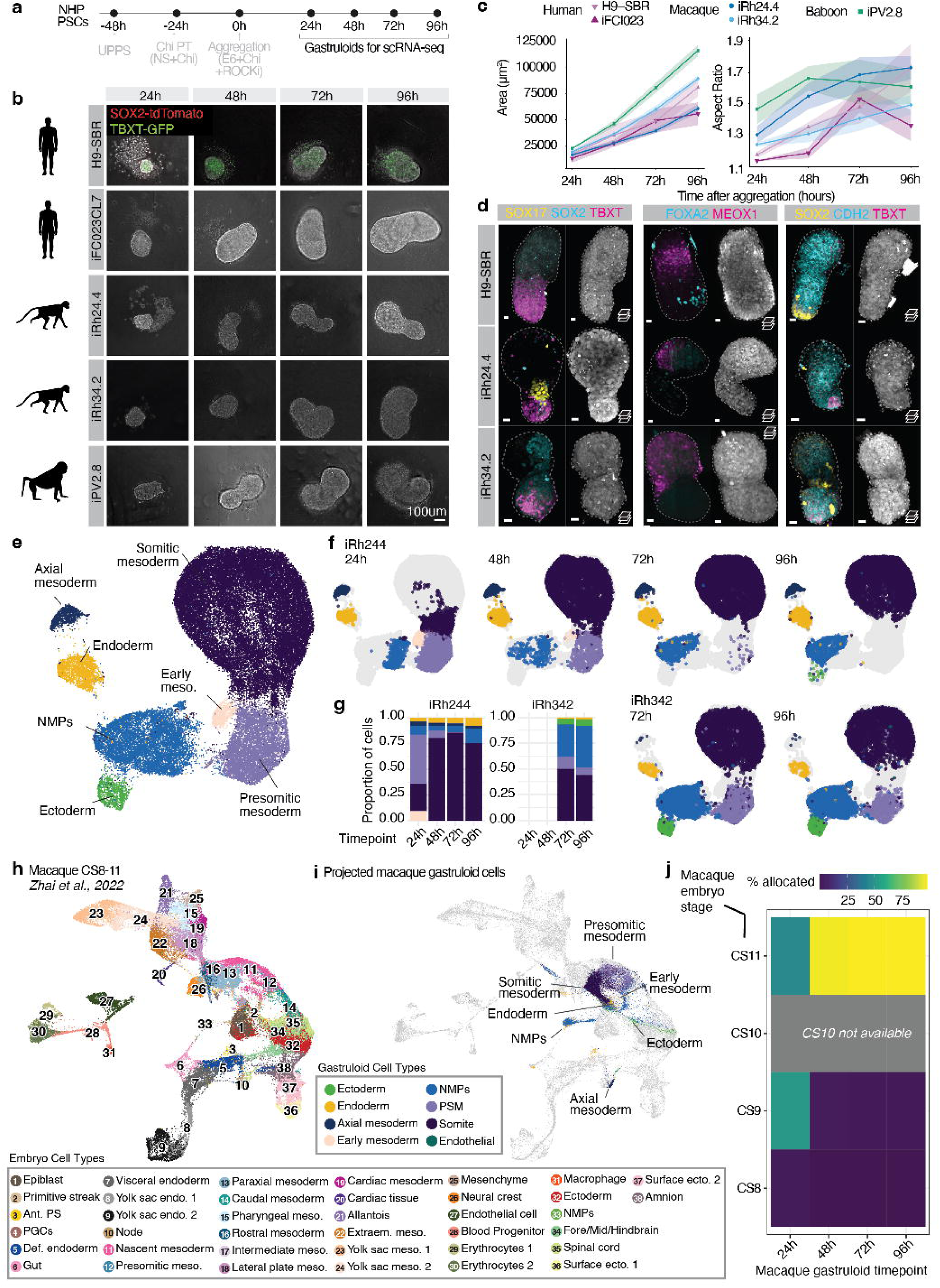
Establishing and characterising the pan-primate gastruloid protocol. **a,** Schematic of the adapted gastruloid protocol for human and non-human primate (NHP) pluripotent stem cells, indicating the timepoints of sample collection for single-cell RNA sequencing (scRNA-seq). Samples were collected from 24 to 96h for iRh24.4 and at 72 and 96h for iRh34.2 cell lines. **b,** Representative brightfield images at 24-hour intervals during gastruloid development for one human embryonic stem cell line (H9-SBR), one human induced pluripotent stem cell (iPSC) line (iFCI023CL7), two macaque iPSC lines (iRh24.4 and iRh34.2) and one baboon pluripotent stem cell line (iPv2.8). **c,** Morphometric analysis of gastruloids from the different cell lines, showing area and aspect ratio. **d,** Max projected images of whole-mount immunocytochemistry of H9-SBR, iRh24.4 and iRh34.2 gastruloids at 72 h. Scale bars, 20 μm. **e,** Single-cell transcriptomic UMAP of macaque gastruloids from across cell lines and timepoints. **f,** UMAPs of macaque gastruloid transcriptomics split by timepoint and cell line. **g,** Proportion of cells assigned to each cluster identity over time. **h,** UMAP of the published macaque embryo dataset^27^, showing the original cell-type annotations. **i,** Projection and subsequent label transfer of macaque gastruloid cells (all timepoints, all cell lines) onto the macaque embryo dataset. **j,** Heatmap of cell allocation following label transfer comparison of macaque gastruloid cells onto the macaque embryonic atlas. Chi, CHIR99021; CS, Carnegie stage; h, hours; NHP, non-human primate; NMP, neuromesodermal progenitor; PGC, primordial germ cell; NS, NutriStem; ROCKi, ROCK inhibitor; UPPS, Universal Primate Pluripotent Stem Cell medium; Ant., anterior; Def., definitive; ecto., ectoderm; endo., endoderm; meso., mesoderm; Extra., extraembryonic.

Gastruloids generated using this pan-primate protocol developed similarly to those produced using the original human protocol: aggregates progressively increased in size, and the initially spherical aggregates broke symmetry and elongated over time, establishing an anterior-posterior axis (Supplementary Table 2, Figure 4b-c). Immunostaining of 72h primate gastruloids confirmed the spatial organisation of lineage domains, including a polarised posterior TBXT^+^ SOX2^+^ neuromesodermal progenitor (NMP) domain and more anterior MEOX1^+^ somitic mesoderm (human H9-SBR and iFCI023CL7, macaque iRh34.2, and baboon iPv2.8 gastruloids), and variably also containing a distinct TBXT^-^ SOX2^+^ neuroectodermal domain (iRh34.2 macaque gastruloids) or SOX17^+^ FOXA2^+^ endodermal domain (iRh24.4 and, to a lesser extent, human H9-SBR gastruloids; Figure 4d, Extended Data Figure 7c). Together, these findings indicate that the adapted protocol preserves the major features of gastruloids, including their establishment of germ layer progenitors and their anteroposterior axial organisation.

Given this, we next investigated in more detail the cell-type composition of NHP gastruloids by single cell transcriptomics, focusing on the rhesus macaque gastruloids from 24-96h post-aggregation. As we previously saw in human gastruloids, macaque gastruloids contained populations corresponding to NMPs, presomitic mesoderm, somitic mesoderm, axial mesoderm, endoderm, and early mesoderm (Figure 4e-g; Extended Data Figure 7d). In contrast to human gastruloids, macaque gastruloids lacked populations characteristic of the late primitive streak, the determination front, cardiac mesoderm, and lateral plate mesoderm, while retaining a distinct ectodermal population (*SOX2*, *TUBB3, PAX3*) not present in the human gastruloid dataset (Figure 4e-g; Extended Data Figure 7d-e). Variability between the two macaque cell lines, iRh24.4 and iRh34.2, also occurred, similar to that seen across the human ESC lines. In this case, the iRh34.2 gastruloids retained a population of presomitic mesoderm at 72 and 96h that was largely absent at these timepoints in the iRh24.4 gastruloids (Figure 4f-g). Conversely, iRh24.4 gastruloids had a higher proportion of endoderm and axial mesoderm cell types than iRh34.2 (Figure 4f-g), perhaps indicating a similar aPS/pPS bias in macaque gastruloids, although both did indeed include a high proportion of somitic mesoderm cell fates.

We next sought to benchmark the macaque gastruloid data against the embryo using a published cynomolgus macaque gastrulation dataset from across CS8, CS9 and CS11 (Figure 4h)^27^. Projection of gastruloid cells onto the embryonic reference demonstrated concordance between annotated gastruloid populations and predicted embryonic cell identities, with the absence of any extraembryonic cell types in gastruloids (Figure 4i; Extended Data Figure 7e). This demonstrates that macaque gastruloids generated using a unified pan-primate protocol recapitulate conserved developmental cell types across multiple lineages, similar to those found in primate embryos.

The macaque gastruloids also showed evidence of temporal progression, accompanied by the emergence of increasingly mature cell states relative to earlier timepoints. Rhesus macaque gastruloid cells were most similar to CS9 at 24h and CS11 at 48-96h (noting that the embryonic reference does not include a CS10-staged embryo; Figure 4j, Extended Data Figure 7f). This progressive maturation may reflect the continued differentiation of early lineage-specified populations, facilitated by endogenous signalling that occurs between tissues. We thus decided to explore exactly how such cross-tissue signalling mechanisms might underlie cell fate emergence in the self-organising primate gastruloids.

### Multilineage primate gastruloids facilitate co-development and endothelial emergence

Given that the human and macaque gastruloid models both progressively establish more mature cells over time in a self-organising manner, we next wanted to explore in more detail how their multilineage nature facilitates such emergence and maturation. One of the most interesting populations of cells that we observed across both human and macaque gastruloids is a small cluster of endothelial progenitors that arise at later timepoints (72 and 96h; Figure 5a). While Seurat-based clustering was not able to identify this rare cell type alone, we instead used gene signature enrichment scores to identify a small population of early endothelial progenitors (*CD34*, *KDR*) which included a subset of more committed endothelial cells (*FLI1, TAL1, PLVAP, TIE1, PROX1, KDR, CD34, PECAM1 (CD31), VWF, CDH5, ERG, ESAM, ECSCR, NOS3*; Figure 5a-b, Extended Data Figure 8a-b). Immunofluorescence confirmed the presence of squamous CD34^+^ cells distributed along the anterior–posterior axis, usually situated right next to the epithelial tube of endodermal (FOXA2^+^) human and macaque cells (Figure 5c, Extended Data Figure 8c), leading us to consider whether interactions between the endoderm and emerging endothelium might be important in the establishment of this cell type. These CD34^+^ cells co-expressed KDR and CDH5 but lacked the more mature endothelial marker CD31 (PECAM1) or c-KIT, consistent with an early endothelial progenitor identity^62^ (Extended Data Figure 8c-d). We also noted that the human gastruloids (RUES2-GLR) and macaque gastruloids (iRh24.4), for which we observed clear endothelial cells both bioinformatically and by IF, had stronger aPS compositional biases than either of the pPS-biased lines (human H9-SBR and macaque iRh34.2), in which endothelial cells were absent (Figure 5d; Extended Data Figure 8e). This observation led us to consider whether the absence of the Nodal-dependent aPS-related fates (including endoderm) in some gastruloids thus led to the absence of endothelium in these lines as well.

**Fig. 5.**
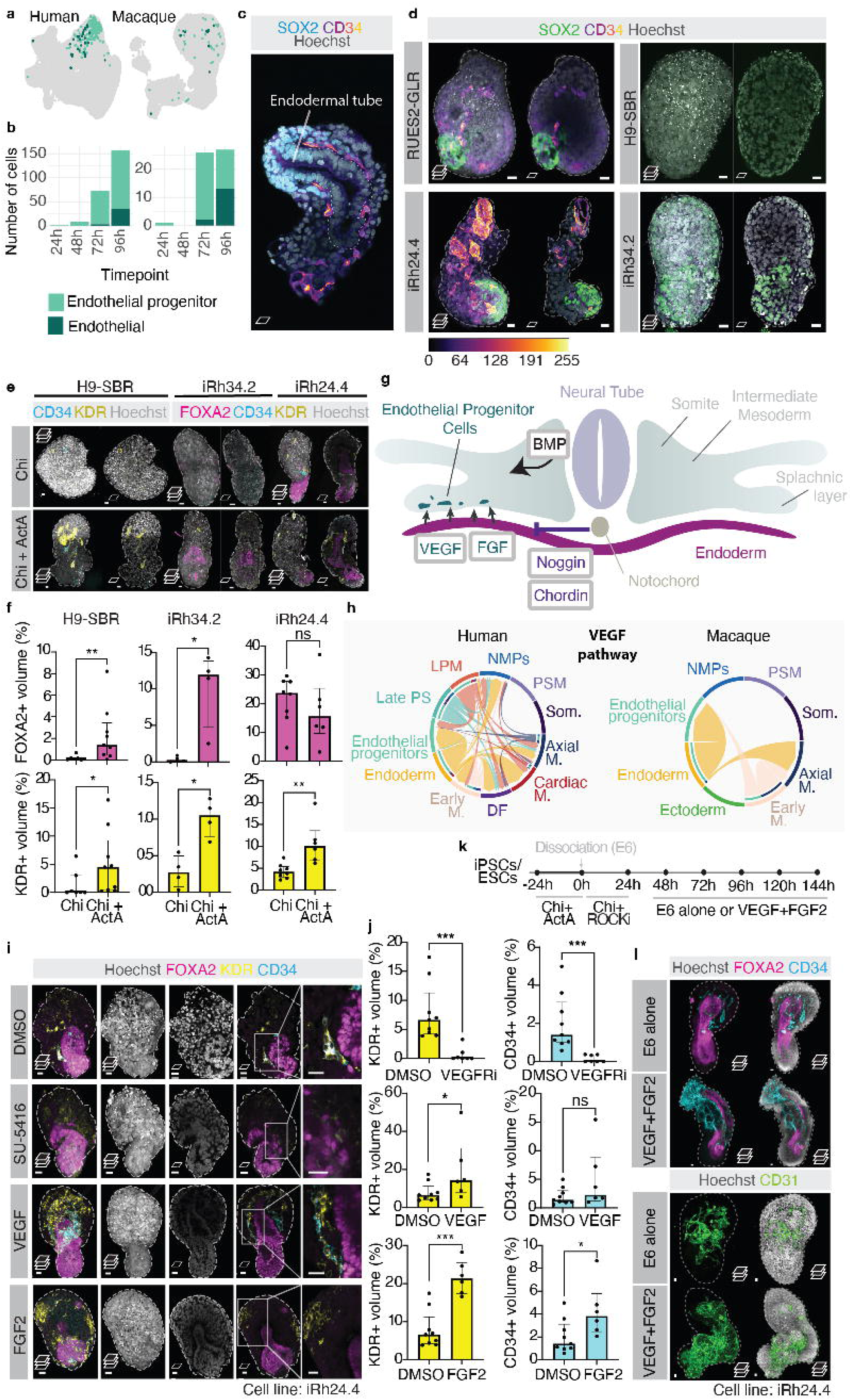
Endothelial cells and cross-tissue signalling modulation in primate gastruloids. **a,** Annotation of cell identities associated with the mesoderm-to-endothelial transition in the human and macaque gastruloid UMAPs. Endothelial progenitors were identified based on KDR and CD34 gene expression module score, and endothelial cells based on a FLI1, TAL1, PLVAP, TIE1, PROX1, KDR, CD34, CD31 (PECAM1), VWF, CDH5, ERG, ESAM, ECSCR and NOS3 expression module score (see Methods). **b,** Number of endothelial progenitor and endothelial cells identified in the human and macaque gastruloid datasets across developmental timepoints. **c,** Confocal slice of a 120h iRh24.4 macaque gastruloid showing the endothelial cells (CD34^+^) surrounding the endodermal tube (dotted outline). Scale bar, 20 μm. **d,** Max projection images (as indicated by stacked square schematic) and single confocal sections (as indicated by single square schematic) of whole-mount immunocytochemistry of RUES2-GLR, H9-SBR, iRh24.4 and iRh34.2 gastruloids at 96 h. CD34 expression is displayed using the Inferno lookup table (LUT), with the corresponding intensity scale shown at the bottom of the panel. Scale bars, 20 μm. **e,** Max projected images and single confocal sections of whole-mount immunocytochemistry of H9-SBR, iRh24.4 and iRh34.2 gastruloids at 96h following exposure at −24 to 0 h to Chi alone, as per the standard gastruloid protocol, or Chi combined with the Nodal pathway activator Activin A (ActA) at the same time point. Scale bars, 20 μm. **f,** Quantification of FOXA2 and KDR immunostaining in 96-h gastruloids following exposure from −24 to 0 h to C alone or Chi combined with ActA. Marker-positive volume is expressed as a percentage of the total Hoechst-positive volume. Barchart data are presented as median bars with interquartile range (IQR) error bars, with individual points representing individual gastruloid values. Statistical significance was assessed using unpaired Mann–Whitney U-test. **g,** Schematic of signalling interactions between neighbouring tissues during endothelial specification in the mammalian embryo. **h,** CellChat-predicted ligand-receptor interactions of the VEGF signalling pathway in human and macaque gastruloids. **i,** Max projected images and single confocal sections of whole-mount immunocytochemistry of iRh24.4 gastruloids at 96h following treatment with vehicle control O.1% DMSO, the 4um VEGFR inhibitor SU5416 (VEGFRi), 100ng/ml VEGF121 (VEGF) or 100ng/ml FGF2 between 48 and 96h post-aggregation. Scale bars, 20 μm. **j,** Quantification of KDR and CD34 immunostaining in iRh24.4 gastruloids at 96h following modulation of VEGF or FGF signalling from 48 to 96 h. Marker-positive volume is expressed as a percentage of the total Hoechst-positive volume. Bar chart data are presented as median bars with interquartile range (IQR) error bars, with individual points representing individual gastruloid values. Statistical significance was assessed using unpaired Mann–Whitney U-test. **k,** Schematic of the protocol used to assess the developmental progression of endothelial progenitors in gastruloids. Gastruloids were cultured until 144h in E6 medium alone or E6 supplemented with VEGF121 and FGF2. **l,** Max projected images of whole-mount immunocytochemistry of iRh24.4 gastruloids at 144h cultured in E6 medium alone or supplemented with VEGF121 and FGF2 between 48 and 72h after aggregation, to assess endothelial cell progression. Dotted line indicates the overall shape of the gastruloid. ActA, Activin A; Chi, CHIR99021; CS, Carnegie stage; DMSO, dimethyl sulfoxide; FGF2, fibroblast growth factor 2; h, hours; IQR, interquartile range; LUT, lookup table; VEGF, vascular endothelial growth factor; VEGFR, vascular endothelial growth factor receptor; VEGFRi, VEGFR inhibitor (SU5416). ns, not significant; *, P < 0.05; **, P < 0.01; ***, P < 0.001; ****, P < 0.0001.

Given that endothelial specification in the embryo depends on a precisely orchestrated context-dependent signalling between the endoderm and competent mesodermal cells^63^, we reasoned that similar cross-tissue signalling in the gastruloid may likewise promote the specification of endothelial progenitors. To test this, we modulated Nodal signalling in non-endothelium-producing lines (human H9-SBR and macaque iRh34.2) by exposing cells to 12.5 ng/ml Activin A, in combination with the initial Chi pulse, from −24 to 0h before gastruloid induction. Activin A increased the proportion of FOXA2⁺ endoderm in these gastruloids (Supplementary Table 2a), and likewise also increased the proportion of KDR⁺ cells across lines (Supplementary Table 2b; Figure 5e-f). The same treatment applied to the lines that already established endothelial progenitors in the absence of Activin A (such as iRh24.4) did not change the proportion of FOXA2^+^ endoderm, but did still increase the proportion of KDR^+^ progenitor cells (Supplementary Table 2c; Figure 5e-f, Extended Data Figure 8f). Activin A exposure increased the number of CD34⁺ cells in iRh34.2 (Supplementary Table 2d), but not in H9-SBR or iRh24.4 (Supplementary Table 2e; Extended Data Figure 8g). Thus, biasing gastruloids towards an aPS state promotes endothelial specification but is not sufficient to drive full endothelial differentiation, suggesting that additional context-dependent signals are required.

We next turned our attention to the potential origins of these endothelial cells. In the mammalian embryo, the endothelium arises from a range of origins^63^ including the intermediate mesoderm^64,65^, paraxial mesoderm^66,67^ or splanchnic lateral plate mesoderm^68^ to form the first embryo proper-derived vascular system, including the dorsal aorta^69^. This is because VEGF receptor (e.g. VEGFR-2, also known as KDR or Flk-1)-expressing mesodermal cells are competent to respond to VEGF signalling, alongside the FGF signalling from ligands produced by the adjacent endoderm (Figure 5g). We therefore wondered which cell type in primate gastruloids might be competent to become endothelial progenitors *in vitro*. Turning back to our classification of endothelial progenitors, we explored how varying the threshold on the module score changed the fraction of cells that passed, and examined their original clustering-derived identity (Extended Data Figure 8h). Interestingly, we found that the human gastruloid endothelial progenitors were mostly found within cardiac and lateral plate mesoderm populations, while the macaque gastruloid endothelial progenitors were mostly classed as somitic mesoderm, likely given the absence of LPM in macaque gastruloids (Extended Data Figure 8a, h). Indeed, only human endothelial populations had high levels of the endocardial marker, *NFATC1* (Extended Data Figure 8a), which might indicate that organotypic specification dependent on mesodermal origin is occurring and differing between the two systems. This observation supports the notion of plasticity in endothelium-competent mesoderm, depending largely on which mesodermal subtype is present within the different gastruloids.

The proposed endoderm-driven bias of competent mesoderm towards the endothelial fate led us to investigate how cross-tissue interactions were promoting endothelial emergence in gastruloids. We used bioinformatic approaches to infer possible ligand–receptor interactions using CellChat in the human and macaque gastruloid datasets. Consistent with known endothelial-promoting signalling pathways in the embryo^70,71^, the inferred intercellular communication network was enriched for fibronectin (FN), VEGF, BMP and FGF signalling pathways between endoderm and endothelial progenitors (Figure 5h; Extended Data Figure 9). To experimentally test whether endogenous signalling through these pathways might play a role in establishing gastruloid endothelium, we performed targeted pathway perturbations between 48 and 96h of gastruloid development. We focused on VEGF and FGF signalling, as these pathways are established regulators of endothelial specification *in vivo* and were among the strongest signalling interactions identified by CellChat analysis (Figure 5h, Extended Data Figure 9). Inhibition of VEGF signalling (VEGFi, 4 μM SU5416^72^) significantly reduced KDR^+^ populations across all cell lines and CD34^+^ populations in H9-SBR and iRh24.4 gastruloids (Supplementary Table 2f). Conversely, addition of recombinant VEGF (100 ng/ml VEGF121) significantly increased KDR^+^ populations across all cell lines and CD34^+^ populations in H9-SBR and iRh34.2 gastruloids (Supplementary Table 2c). Similarly, FGF2 (100 ng/ml) addition significantly increased both KDR^+^ and CD34^+^ populations across all cell lines (Supplementary Table 2d; Figure 5i-j, Extended Data Figure 10). Together, these findings support the hypothesis that endothelial specification in gastruloids utilises endogenous VEGF- and FGF-mediated signalling pathways to promote endothelial commitment.

To further validate endothelial identity and assess their developmental potential, we extended gastruloid culture to 144h, as endothelial populations remained relatively immature at 96h. Gastruloids were cultured with or without additional VEGF and FGF supplementation from 48h onwards (Figure 5k). By 144h, KDR⁺ and CD34⁺ populations had expanded and formed plexus-like structures, accompanied by the emergence of later endothelial markers, including CD31 and c-KIT, particularly following VEGF and FGF treatment (Figure 5l). To further validate the endothelial identity of these cells, we performed an *in vitro* tube formation assay. FACS-sorted CD34+ endothelial cells derived from gastruloids at 144h generated using the macaque iRh34.2 cell line formed tube-like networks in two-dimensional culture under conditions promoting vascular network formation (Extended Data Figure 10h-i). These findings indicate that, although endothelial progenitors arise spontaneously in primate gastruloids, prolonged culture and modulation of the signalling environment promote their expansion, maturation and organisation into tubular vascular endothelium-like networks.

Taken together, these results show that multilineage, organised primate gastruloids can facilitate emergence of diverse cell types, including embryonic endothelium, through co-developmental signalling and feedback that mirrors the regulatory logic of cell emergence in embryos. Moreover, experimental modulation in these minimal models can begin to reveal how tissue-tissue interactions - such as endoderm to competent mesoderm - set up the necessary conditions for the emergence of rare cell fates.

## Discussion

In this work, we show that cell fate emergence in primate gastruloids leads to a broad spectrum of cell fates and lineages, with high concordance to the embryo and conservation across gastruloids from related primate species. Given that the standard gastruloid protocol includes minimal signalling modulation, this emergence likely arises from endogenous signalling and local feedback that drive lineage diversification in a spatiotemporally organised manner. As we have shown here, this process recapitulates many of the cell fates that emerge in the early primate embryos.

However, as revealing as the similarities in early stages are, we also observe differences in the cell type composition between the embryo and the final stage gastruloids. While the absence of anterior neural and extraembryonic tissues has been previously described and explained due to the Chi-based protocol^31^, our work here shows that standard primate gastruloids also lack cell types such as cranial mesoderm, pharyngeal mesoderm, myocardium and cardiomyocytes. Given that many of these are anterior structures known to depend on one another^73–75^, and similar co-dependencies have been observed in mouse gastruloids^76^, this once again highlights the modularity of primate development revealed through gastruloids, which mirror only certain portions of the embryo due to dependencies that are otherwise absent in culture.

Our data also reveals the high sensitivity of gastruloids to the starting state of the cells. As self-organising systems, sensitivity to fluctuations and perturbations at early stages is to be expected. In this case, the level of endogenous Nodal in the starting populations appear related to a modular organization of gastrulation that has been observed across mammalian embryos^77^ and gastruloids^46^, where subtle differences in signalling exposure strongly bias subsequent cell-fate outcomes^46,78^. In later stage gastruloids, this manifests as different proportions of cell fates that correspond to spatially-restricted domains of the human embryo, particularly along the dorso-ventral axis. Given our knowledge of primary and secondary gastrulation in mammalian development that establishes early, largely anterior fates (such as cardiac mesoderm) and subsequent axis elongation (driven largely by contributions to the somites and neural tube from the tailbud) respectively^79^, this might indicate that similar modularity of these developmental events can occur *in vitro*, as a general feature of gastrulation.

The variations that we observe across cell lines and within clonal derivatives of one line, are likely to reflect epigenetic landscape differences acquired in PSC state during culture. Heterogeneities in human PSC pluripotent culture^47–49^, biases in lineage fate^80–82^, and stable epigenetic clonal differences^52,53^ have all been well described. Likewise, mouse gastruloids and organoids have both been shown to exhibit biases across clonal populations and lines^50,51^. It is likely that this is therefore a general feature of pluripotent culture, and it will be important to investigate the mechanisms by which these differences arise and are either maintained or abolished and how this subsequently affects downstream decisions. Conversely, it will also be interesting to explore how such sensitivity is counter-balanced by robustness in the context of the embryo.

The close similarities between human and NHP gastruloids reveals strong conservation of this minimal system. However, there were also notable differences, including the presence of a clear ectodermal population and the sustained proportion of NMP-like cells into later timepoints in macaque gastruloids compared to human (Figure 3). It would be interesting, in future, to explore the mechanisms of these differences and whether they have any bearing on known differences across primates^83^. While mouse gastruloids have been extensively used and characterised^10,11,14,60,84–95^, the presentation of new pan-primate protocols may enable us to untangle what is truly human-specific from what is simply primate-specific, through cross-species comparisons across mammalian models. The establishment of pan-primate gastruloid models may also facilitate further applications of the technology towards producing mature cell types or validating therapeutic applications^96^.

Finally, our exploration of the emergence of endothelium in primate gastruloids reveals how co-developmental cross-tissue signalling can lead to the specification of mature cell states, in a spatially organised manner and with progressive maturation. The observation that primate gastruloids specify embryonic endothelium in association with endoderm-derived signals is supported by characterisation of similar mechanisms occurring in other embryonic model organisms^97–101^. Our work implies that the early aPS-biased gastruloids display endoderm-dependent VEGF and FGF signalling, that then acts to specify endothelial precursors, which likely also occurs in early primate development. Many other embryo models that support early vascularisation typically utilise the earliest, extraembryonic yolk-sac derived endothelium^102–108^, so the observation that primate gastruloids specify embryonically-derived endothelium may enable insights into any biological differences between the two lineages. Other SCBEMs which develop endothelium require addition of vascular-promoting factors in order to observe early specification^109–111^. Thus, the observation that endothelium can emerge in anterior-biased gastruloids, even without significant exogenous vascular-promoting factors, allows us to explore the intrinsic and endogenous cross-tissue signalling context of this tissue. This may perhaps, in future, allow us to explore currently unknown questions such as how organotypic endothelium becomes regionally specialised^112,113^.

Likewise, the emergence of endothelium may provide the foundation for subsequent vascularisation - something that has been extensively bioengineered in organoids^114–116^ to try and promote longer culture times with enhanced viability in large structures, towards further maturation^117^. Deliberate co-culture with endothelial progenitors seems to somewhat improve this in organoids^114^, but endogenous specification of endothelium in the context of a multi-tissue structure may improve vascularisation in a manner that is developmentally-faithful^118,119^. Of course, any long-term culture of SCBEMs or enhanced developmental maturation and complexity brought about by vascularisation may also raise important ethical considerations that should be carefully considered^1,120^.

Together, our findings provide insights into the emergence of cellular complexity in primate gastruloids, revealing an inherent modularity in their composition that arises from subtle, Nodal-dependent biases in early differentiation trajectories. Furthermore, our work demonstrates the capacity of cellular self-organisation to generate a diversity of cell types that closely reflects that of the developing primate embryo across Carnegie stages 7–11, and along the full bodyplan. Our novel NHP protocol highlights the conservation of gastruloids across species, revealing features of organisation and co-development that would otherwise be intractable. Throughout, we underscore the importance of co-development and cross-tissue regulation, taking the example of endoderm-based signalling that facilitates early endothelial emergence. These principles of modularity, self-organisation and co-development are not merely features of *in vitro* gastruloid models, but are likely crucial for the regulatory logic of mammalian development, and demonstrates how SCBEMs enable exploration into body plan organisation in the primate development.

### Limitations

We acknowledge several limitations to this work. Firstly, the Nodal signalling-mediation of the aPS-to-pPS bias is limited to bioinformatic and perturbation experiments, and an extensive molecular characterisation of the putative (possibly epigenetic) mechanism underlying the observed Nodal variability is beyond the scope of this work. Secondly, given the scarcity of human and NHP embryo samples, the embryonic atlas is necessarily limited by low numbers of individual specimens, and to bioinformatically comparing rhesus macaque (gastruloid) to cynomolgus macaque (embryonic) samples, which is the closest available approximation. It is likely that, as efforts persist to explore this stage of development in human and NHP species, increasing numbers of samples will become available that can improve the accuracy and representativeness of such comparisons. Finally, while our data suggests that signalling from the endoderm to the mesoderm serves to establish the endothelial lineage in gastruloids, lineage tracing would be further required to prove from which progenitor cells these endothelial cells arise, and how they become competent to respond to signals from the endoderm.

### Data Availability Statement

The datasets generated during the current study will be available in the NCBI Gene Expression Omnibus (GEO) repository when published.

## Methods

### Ethical Statement

Research with human ES cell lines was done under license from the UK Steering Committee Stem Cell Bank. All research on gastruloids was reviewed and approved by the Crick Research Ethics Committee (REC), in accordance with the ISSCR 2024 guidelines on stem cell-based embryo models.

### Human and non-human primate stem cell lines

This study involved the use of embryonic stem cells ESCs and iPSC lines derived from both human and non-human primates. The human ESC lines used were (1) H9 purchased from WiCell (female, WA09)^1^; (2) RUES2-GLR2^2^, female cell line containing SOX17-tdTomato, TBXT-mCerulean and SOX2-mCitrine and kindly gifted to us by by Dr Ali Brivanlou; (3) the dual reporter line H9 SOX2::H2B-tdTomato/T::H2B-GFP^3^ (referred to in this study as H9-SBR) which was kindly gifted to us by Dr Ting Zhou, and H1, a male cell line which purchased from WiCell (WA01)^36^. Human iPSC lines included iFCI023CL7, generated by the Crick Human Embryo and Stem Cell Unit. Non-human primate cell lines included macaque (*Macaca mulatta*) iPSCs (iRh24.4 and iRh34.2, both female) and a baboon (*Papio anubis,* female) iPSC line (iPv2.8)^21^, kindly provided by Prof. Rudiger Behr.

Human cells were routinely cultured under normoxic conditions in NutriStem® hPSC XF medium (Sartorius, Cat. No. 05-100-1A). For experiments using the pan-primate gastruloid protocol, we cultured human cells under reduced oxygen tension (5% O₂), consistent with the culture conditions used for non-human primate PSCs. Alternatively, both human and NHP PSCs were maintained in Universal Primate Pluripotent Stem Cell (UPPS) medium, consisting of StemMACS iPS-Brew XF medium (Miltenyi Biotec, Cat. No. 130-104-368) supplemented with 1 µM inhibitor of Wnt response-1 (IWR-1; Sigma-Aldrich, Cat. No. I0161) and 0.5 µM CHIR99021 (Merck, Cat. No. SML1046).

Pluripotent stem cells were cultured on vitronectin-coated plates (Thermo Fisher Scientific, A14700) and routinely passaged using 0.5 mM EDTA (Thermo Fisher Scientific, 15575020). For the first 24h after passaging, cultures were supplemented with 10 µM Y-27632 (ROCK inhibitor; Tocris Bioscience, Cat. No. 1254). Medium was changed daily. Cultures were regularly tested for mycoplasma contamination by PCR, and the karyotype of human cell lines was assessed by low-pass sequencing. Non-human primate cell line identity was routinely verified by short tandem repeat (STR) amplification and sequencing.

Human umbilical vein endothelial cells (HUVECs; Lonza, CC-3162) were cultured in EGM-2 Endothelial Cell Growth Medium-2 BulletKit (Lonza, CC-3162) on vitronectin-coated plates under reduced oxygen tension (5% O₂). HUVECs were passaged as single cells by incubation with Accutase (Gibco, Thermo Fisher Scientific, A1110501) at 37 °C for 4 min.

### Generation of standard human gastruloids

Human gastruloids were generated based on previously published protocols.^31,61^, with minor modifications. Human embryonic stem cells (ESCs) were maintained in NutriStem® hPSC XF medium and plated in a fresh well 4/5 days before the generation of the gastruloids on vitronectin-coated plates, in the presence of 5 µM Y-27632 (Tocris / BioTechne, 1254) for the first 24h. Cells were passaged either as single cells or as small clumps. For single-cell seeding, cells were dissociated using Accutase at 37 °C for 4 minutes and plated at a density of 4.0 × 10⁴ cells per well in a 6-well plate. Alternatively, cells were passaged as clumps using 0.5 mM EDTA (ThermoFisher Scientific, 15575020), incubated for 5 minutes at room temperature, and plated to reach 10–20% confluency one day after splitting.

One day before the generation of the gastruloids, cells were exposed to a 24h CHIR99021 (Chi) pulse (referred to as pretreatment, from timepoint −24 to 0h of the gastruloid protocol). Following pretreatment, cells were dissociated using Accutase or TrypLE (Gibco, Thermo Fisher Scientific, Cat. No. 12563011), and 400 cells were seeded per well in ultra-low attachment 96-well plates (Greiner Bio-One, Cat. No. 650970) in 40 µL Essential 6 medium (Gibco, Thermo Fisher Scientific, Cat. No. A1516401), supplemented with 5 µM Y-27632 and Chi (Tocris Bioscience, 4423/10) for the first 24h of 3D culture.

At 24h post-aggregation, 150 µL of fresh Essential 6 medium was added to each well. Thereafter, until 96h post-aggregation, the medium was changed daily by removing 150 µL and replacing it with an equal volume of fresh medium. The experimental conditions used for each differentiation and cell line (H1, H9, H9-SBR and RUES2-GLR), including Chi concentrations during pretreatment and treatment, oxygen conditions (hypoxia or normoxia), and the duration of cell culture between the final passage and aggregation, are detailed in Supplementary Table 1.

### Generation of pan-primate gastruloids

To enable direct comparison between human and NHP gastruloids, the protocol was modified to standardize culture conditions across species. As NHP PSCs could not be stably maintained in NutriStem® hPSC XF, human and NHP PSCs were routinely cultured in UPPS medium. Four days before aggregation (day −4), cells were passaged as clumps using 0.5 mM EDTA and maintained for 24h in UPPS supplemented with 5 µM Y-27632. On day −3, cultures were transitioned to NutriStem® hPSC XF medium and maintained in this medium until aggregation. Cells were pretreated with Chi from day −1 to day 0. On day 0, cells were dissociated and 300 cells were seeded per well for gastruloid aggregation. Human and NHP gastruloids generated using this adapted protocol were cultured under hypoxic conditions (5% O₂), with all subsequent steps performed as described above. The differentiation conditions used in each experiment and cell line are detailed in Supplementary Table 1.

### Signalling Perturbations

To investigate the mechanisms underlying the anterior primitive streak (aPS) and posterior primitive streak (pPS) bias observed across human cell lines, H9 and H1 cells were exposed to 12 ng/ml Activin A (Peprotech, 120-14P) or 10 µM SB431542 (Selleck Chemicals, S1067) during the 24 h preceding aggregation −24 to 0h of the gastruloid protocol (pretreatment).

To investigate the relationship between endoderm and endothelial specification, human and non-human primate (NHP) cells were exposed to 12.5 ng/ml Activin A during the 24 h preceding aggregation (pretreatment) (−24 to 0 h of the gastruloid protocol). To perturb signalling pathways potentially involved in endothelial progenitor specification, gastruloids were treated between 48 and 96h of development with the VEGF inhibitor SU5416 (VEGFi, 4 µM; Biogems 2044690), VEGF121 (100 ng/ml; GenScript Biotech, Z03140-10) or FGF2 (100 ng/ml; Thermo Fisher Scientific, 100-18B-50UG). At 96 h, gastruloids were collected and analysed by immunofluorescence staining for KDR and CD34.

To assess the capacity of endothelial progenitors to undergo further maturation, cells were exposed to 12.5 ng/ml Activin A during the 24 h preceding aggregation (−24 to 0 h), and gastruloid culture was extended to 144 h. From 48 to 144 h, gastruloids were cultured in Essential 6 medium (Thermo Fisher Scientific, A15164-01) either without additional growth factors or supplemented with VEGF121 (100 ng/ml; GenScript Biotech, Z03140-10) and FGF2 (100 ng/ml; Thermo Fisher Scientific, 100-18B-50UG). Gastruloids were collected at 144 h and analysed by immunofluorescence staining.

### Endothelial Tube-formation Assay

For the tube formation assay, 24-well plates were coated with 250 µl per well of growth factor-reduced, LDEV-free Matrigel basement membrane matrix (Corning, 354230) and incubated at 37 °C for 1 h to allow polymerization.

Gastruloids were generated in six 96-well plates and cultured for 144 h in Essential 6 medium supplemented with 100 ng/ml VEGF121 (VEGF) and 100 ng/ml FGF2 between 48 and 96 h post-aggregation. At 144 h, gastruloids were collected and dissociated into single cells by incubation with TrypLE Select (Fisher Scientific, 12563011) at 37 °C for 4 min. Cells were washed twice with PBS and resuspended in PBS containing 1% bovine serum albumin (BSA) and an Alexa Fluor 647-conjugated rabbit monoclonal anti-CD34 antibody (Abcam, clone EPR27432-54). Cells were incubated in the antibody solution for 30 min on ice with agitation, protected from light, before being washed twice and resuspended in PBS.

CD34-positive (CD34⁺) and CD34-negative (CD34⁻) cell populations were isolated in different wells by fluorescence-activated cell sorting (FACS) using a BD FACSAria Fusion cell sorter. For each population, 5 × 10⁴ cells were seeded per well onto Matrigel-coated plates in endothelial growth medium (EGM-2 BulletKit; Lonza, CC-31620), and cultured at 37 °C in 5% CO₂ for 24 h. Finally, cells were fixed with 4% paraformaldehyde (PFA), imaged by light microscopy and subsequently processed for immunocytochemistry.

### Clonal derivation

PSCs maintained in NutriStem medium were dissociated into single-cell suspensions using TrypLE for 3 min at 37 °C. Cells were collected by centrifugation, resuspended in PBS and single-cell sorted using a BD FACSAria Fusion cell sorter (BD Biosciences) with a 100 µm nozzle. Individual cells were sorted into single wells of vitronectin-coated 96-well tissue culture-treated plates (Corning, 3595) containing mTeSR1 medium (STEMCELL Technologies, 05850) supplemented with 1× CloneR2 (STEMCELL Technologies, 100-0691; 1:10 dilution) and 1× penicillin–streptomycin (Gibco, 15140122; 1:100 dilution). Medium was topped up after 3 days and subsequently changed every other day, and clonal outgrowth was monitored using a Celigo imaging cytometer (Revvity). Colonies derived from individual cells were subsequently expanded to establish monoclonal PSC lines. Established clones were cryopreserved and karyotyped before gastruloid generation.

### Low Pass Sequencing

Confluent cells were detached using 0.5 mM EDTA for 3 min at 37 °C. Cells were collected by centrifugation, and the resulting cell pellets were stored at −80 °C until further processing. Genomic DNA (gDNA) was extracted using the DNeasy Blood & Tissue Kit (QIAGEN, cat. no. 69504), according to the manufacturer’s instructions. Purified gDNA was submitted to the Genomics Science Technology Platform at the Francis Crick Institute for sequencing and analysed using established platform protocols.

### Immunostaining

Gastruloids were collected into glass plates and washed at least twice with PBS before fixation in 4% paraformaldehyde (PFA; Thermo Scientific, 043368.9M, or Merck Sigma-Aldrich, F8775). Alternatively, gastruloids were fixed directly in 96-well plates by adding 12% PFA to the culture medium to a final concentration of 4%. In both approaches, after fixation, gastruloids were subsequently washed at least twice with PBS.

Gastruloids were blocked for 30 min to 2 h at room temperature in PBSFT (PBS supplemented with 0.1% Tween (Merck, Cat. No. 11332465001) or 0.1/0.2% Triton X-100 (Merck, T8787) and either 10% FBS (Gibco, 10270) or 0.1/0.2% BSA (Sigma-Aldrich, A9647)). Primary antibodies were diluted in PBSFT and samples were incubated overnight at 4 °C. Following primary antibody incubation, gastruloids were washed 6–8 times with PBSFT before incubation with secondary antibodies and nuclear stains for either 4 h at room temperature or overnight at 4 °C. Samples were subsequently washed twice with PBS. All incubation and wash steps were performed with gentle rocking. Details of all primary and secondary antibodies and nuclear stains used in this study are provided in Supplementary Table 3. The staining protocols used for individual experiments are summarized in Supplementary Table 4.

For standard imaging, gastruloids were mounted on glass slides or between two coverslips using SecureSeal imaging spacers (Grace Bio-Labs, Cat. No. GBL654008-100EA). ProLong Glass Antifade Mountant (Thermo Fisher Scientific, Cat. No. P36982), RapiClear 1.52 (SunJin Lab, Cat. No. RC152001) or ScaleS4^121^ was used as the mounting or clearing medium, depending on the experiment. For tissue clearing, stained 144 h gastruloids were transferred to RapiClear 1.52 or ScaleS4 clearing solution containing 40% D-(−)-sorbitol (Sigma-Aldrich, S6021), 10% glycerol (Sigma-Aldrich, G5516), 4 M urea, 0.2% Triton X-100 (Sigma-Aldrich, X100-5ML) and 20% DMSO (Sigma-Aldrich, D2438), mounted between two coverslips using spacers and imaged immediately.

### Imaging

Full details of imaging hardware and settings are provided in Supplementary Table 4.

#### Confocal imaging

Confocal imaging was performed using a Zeiss LSM 880 inverted confocal microscope (Carl Zeiss Microscopy, Germany), equipped with either a Plan-Apochromat 40×/0.95 NA or a Plan-Apochromat 20×/0.8 NA objective; a CSU-W1 SoRa spinning-disk confocal microscope (Yokogawa Electric Corporation, Japan); or a Leica SP8 confocal microscope (Leica Microsystems, Germany), equipped with a 40×/1.4 NA Plan-Apochromat objective (Supplementary Table 4). Z-stacks were acquired with a step size of 2–5 µm, depending on the experiment. Each optical section was averaged 4 times unless otherwise stated. Tiled images were acquired with a 10% overlap.

Image acquisition was performed using Zeiss ZEN Black 2.3 SP1 software or OLYMPUS cellSens Dimension 4.1. Confocal images presented in this manuscript are shown either as single optical sections or as maximum intensity projections, unless otherwise indicated. Image processing and visualization were carried out using Fiji (v2.14.0/1.54f) or Imaris (v10.1.1, Oxford Instruments).

#### Live imaging

Bright-field and fluorescence images of developing live gastruloids were acquired using the Incucyte® Live-Cell Analysis System (Sartorius, Germany) or the ImageXpress Confocal HT.ai High-Content Imaging System (Molecular Devices, USA). Supplementary Videos 1–4 were encoded at 7 frames per second (fps) (Supplementary Table 4).

### Image analysis

#### Morphometric analysis

Morphological features of gastruloids were assessed from daily brightfield images acquired using the ImageXpress Confocal HT.ai system. Image analysis was performed using Fiji/ImageJ (2.14.0/1.54f) ^8^.

For segmentation, a standardized image-processing pipeline was applied in Fiji. Briefly, images were processed sequentially using contrast enhancement (“Enhance Contrast”, saturated = 0.35), gamma adjustment (γ = 2.5–4.5), Gaussian blur (σ = 4–5), and background subtraction (rolling ball radius = 50–100, light background). Images were then thresholded using the Huang2 method, followed by median filtering (radius = 25), conversion to binary masks, and hole filling. Segmented objects were identified using the “Analyze Particles” function with size and circularity filters (10,000–400,000 pixels; circularity 0.01–1.00), and results were visually inspected using overlay masks. For segmentation shown in Extended Data Figure 3d, images were processed using contrast enhancement (“Enhance Contrast”, saturated pixels (%)= 1), followed by automatic thresholding using the Triangle method. Images were subsequently converted to binary masks, holes were filled, and median filtering was applied (radius = 30). Segmented objects were then identified using the “Analyze Particles” function with a minimum size threshold of 10,000 pixels, while objects touching the image edge were excluded. Structures that could not be reliably segmented by the automated analysis pipeline were excluded from the analysis. Exclusion criteria included structures touching the edge of the image, structures that were out of focus, and wells containing fibres or other particles that interfered with image segmentation. In selected experiments, segmentation was performed manually using the freehand selection tool in Fiji (define). Fiji/ImageJ was subsequently used to extract morphometric parameters including area, aspect ratio major axes/minor axes of the best-fitting ellipse. All measurements were exported as CSV files and further processed and analyzed in GraphPad Prism (version 10.6.1). For the morphometric analysis shown in Extended Data Fig. 7b, differences in projected area and aspect ratio across developmental time points (24–96 h) were assessed using linear mixed-effects models fitted separately for each cell line in R (nlme package). Measurements were log-transformed, with developmental time included as a categorical fixed effect and experiment and time point nested within experiment as random intercepts, accounting for dependencies among individual gastruloid measurements and unequal sample sizes. Models were fitted using restricted maximum likelihood (REML), allowing residual variances to differ across time points. Pairwise comparisons between consecutive time points and between 24 and 96 h were performed using estimated marginal means (emmeans package), with containment degrees of freedom and Šídák correction for multiple comparisons. Effect sizes were back-transformed and expressed as ratios of geometric means with adjusted 95% confidence intervals.

#### Volumetric quantifications

Confocal images of gastruloids stained with Hoechst, FOXA2, KDR and CD34 were analysed using Imaris. Analysts were blinded to experimental condition for quantification, and unblinded only after completion of the analysis for data visualization and statistical analysis. Volumetric analysis was performed using the Imaris Surface Creation tool to generate three-dimensional surfaces for each channel. Surfaces were segmented using absolute intensity thresholding, and volumes were extracted using the Imaris object statistics function. Owing to variability in staining intensity and morphology between individual gastruloids, surface smoothing, absolute intensity thresholds and minimum voxel number were adjusted individually for each image to ensure accurate segmentation.

### Embryonic Datasets

The human single cell, spatial transcriptomics and macaque single cell transcriptomics were all previously published or preprinted (to be made publicly available upon publication). Data from available resources can be accessed under submission numbers gsa-human: HRA007143 (10x human embryo dataset) and GSE193007 (10x macaque embryo dataset).

### Single-cell RNA sequencing

Gastruloids were processed for Chromium Next GEM Single Cell 3ʹ single-cell RNA-sequencing using the recommended protocol by 10x Genomics. In brief, gastruloids were mechanically dissociated after incubation in TrypLE Select (Fisher Scientific, 12563011) at 37°C. After washing, the corresponding volume of cell suspension containing ∼16,000 cells was used for loading onto a 10x Chromium Next GEM Chip G (PN-1000127, 10x Genomics). Libraries were sequenced twice in a NovaSeq 6000 (Illumina) using 100bp paired-end reads, to achieve a minimum target of 50,000 reads per cell. Reads were mapped to the GRCh38-2020-A *Homo sapiens* or Mmul_10 *Macaca mulatta* genome builds using CellRanger v7.0.1.

The count matrices generated by CellRanger were imported into R (v4.2.0) and processed using Seurat (v5) using Read10X() and CreateSeuratObject() with the following parameters min.cells=5, min.features=500. Low-quality cells were filtered out by the following parameters: for human samples, the number of detected genes higher than 3000 and lower than 9000; number of counts higher than 5000 and lower than 55000, fraction of mitochondrial genes higher than 0.25% and lower than 10%; and the fraction of ribosomal genes higher than 5% and lower than 30%. For macaque samples: number of detected genes higher than 2000 and lower than 9000; number of counts higher than 5000 and lower than 55000, and the fraction of ribosomal genes higher than 5% and lower than 25%. Doublets were scored with scDblFinder but were not excluded from further analysis.

The filtered counts were log-normalized using the default scale factor (10,000). The top 5,000 variable features were found with the variance stabilizing transformation (‘vst’) selection method and were used for dimensionality reduction, first principal component analysis using 50 principal components, and subsequently as a seed for UMAP using the first 30 principal components. Samples were integrated using IntegrateLayers() and the Harmony integration method on the PCA reduction. UMAP was run on the Harmony embedding (dims = 1:30) followed by FindNeighbours(dims=1:50), and FindClusters(resolution = 0.5, and the Louvain method). Clusters were manually annotated based on the expression of markers. Endothelial cells were annotated as any cells whose computed score with AddModuleScore() using the following genes *FLI1, TAL1, PLVAP, TIE1, PROX1, KDR, CD34, PECAM1, VWF, CDH5, ERG, ESAM, ECSCR, NOS3* was higher than 0.25.

Module scores were calculated for the anterior primitive streak (NODAL, EOMES, LHX1, FOXA2) and posterior primitive streak signatures (CDX2, HOXA1, FGF8, EVX1). The differentially expressed genes in the late primitive streak cells between the RUES2-GLR and H9-SBR cells were computed using DESeq2 as ∼Timepoint+Cell_line from the sum of the raw counts per sample.

Putative endothelial progenitors were identified with a two-gene module score (KDR and CD34) as human cells with a score equal or higher than 0.75 or equal or higher than 0.5 for macaque cells.

#### Cross-modality human embryo reference

The published human embryo single-cell RNA-seq^26^ and spatial transcriptomic^59^ datasets were integrated to generate a cross-modality reference.

Firstly, annotations were manually collapsed onto a shared unified cell type annotation (see Supplementary Table 5). Genes were subset to the shared genes between the two datasets. The Seurat objects were then merged and re-normalised using 2000 variable features, scaled, PCA-reduced, and integrated using Harmony by dataset prior to computing a UMAP embedding for plotting and label transfer.

#### Reference mapping and label transfer

Seurat’s FindTransferAnchors was used with the first 15 dimensions for the macaque reference and the first 30 dimensions for the cross-modality reference. TransferData() with k.weight=100 was used to predict cell type, and embryonic stage. MapQuery() was used to project gastruloid stage onto the reference UMAP space. For plotting, the allocation was summarised as the percentage of each gastruloid cell type assigned to each reference label or each timepoint assigned to each embryonic stage.

#### In silico stage allocation

Stage allocation was done by determining the percentage of cells per timepoint assigned to each embryonic stage by label transfer. Alternatively, transcriptional similarity was inferred by pseudobulked pair-wise correlation. For this, counts were aggregated using AggregateCounts() per gastruloid timepoint and per embryonic stage over the shared variable features. Reads were normalised and log1p() transformed prior to calculating the Spearman rho for all timepoint-stage pairs.

The dtw package was used for dynamic time warping analysis. The cost matrices were computed as 1-(%allocated/100) from the label transfer-allocation matrix or alternatively 1-rho from the Spearman correlation matrix. The following parameters were used to compute the path of optimal alignment: step.pattern = symmetric2, open.begin = FALSE, and open.end = FALSE.

#### Spatial mapping of gastruloid-equivalent cells

Cells from human gastruloids at 96h were mapped to their embryonic nearest neighbours in the CS11 Xenium dataset. Gastruloid cells were projected into the reference’s latent space using FindTransferAnchors() and MapQuery() on the shared gene set, and the 10 nearest embryonic neighbours (kNN) of each gastruloid cell were identified. In total, 26,449 gastruloid cells were mapped to 18,815 unique embryonic cells, due to instances where many gastruloid cells mapped to the same embryonic cell. Aligned XY coordinates from the CS11 embryo were used to reconstruct the spatial position of embryonic cells that were identified as a nearest neighbour of any given gastruloid cell.

#### Cell-cell communication analysis

CellChat objects were built from the log-normalised RNA assay grouped by annotated cell type including the putative endothelial progenitor cells. For both species, the full CellChatDB.human ligand-receptor database was used. The following functions were used to infer cell-cell signalling, as per the default vignette: subsetData, identifyOverExpressedGenes, identifyOverExpressedInteractions, computeCommunProb(type = "triMean"), filterCommunication(min.cells = 10), computeCommunProbPathway, aggregateNet. To study the communication between the endoderm and endothelial progenitor cell types, the Seurat objects were subset to those two populations and the CellChat pipeline was re-run with the default parameters for computeCommunProb() prior to extracting the directional communication pairs with subsetCommunication().

## Acknowledgements

We are deeply grateful to the donors who provided the embryonic samples, and to Professor Han Zhao for sharing their dataset. We are also very grateful to Professor Alfonso Martinez Arias for his feedback and discussion during this work. We would like to thank all those who shared cell lines with us, including Dr Ting Zhou, Dr Ali Brivanlou and Prof Rudiger Behr. We are grateful to the thesis committees of the PhD students who worked on this project, including J.C.R. (Dr James Briscoe, Prof Kathy Niakan and Dr Alessandra Vigilante) and P.K. (Dr Cristina Dias, Dr Alberto Elosegui-Artola and Dr Vivian Li) for supporting them through their training. We would also like to extend our gratitude to Dr Arthur Radley (Briscoe lab) and Dr James Boot (at the Bioinformatics and Biostatistics facility), for their help with bioinformatic analyses. In addition, much of this work was supported by various Science and Technology Platforms at the Francis Crick Institute, including Crick Advanced Light Microscopy (CALM), Advanced Genomics, Screening and Automated Science, Flow Cytometry and Bioinformatics and Biostatistics (BABs) to whom we are very grateful.

## Funding

I.R.P. received funding from the Klaus Tschira Boost Fund (KT45) / Walter Benjamin Programme (6917/1-1; 1-2). A.D. was supported by an EMBO Postdoctoral Fellowship (ALTF 948-2022) and by the European Union under Horizon Europe Project 101060346. L.L. is funded by the NSFC (Project 32541055 and Project 32570954) and the Westlake Education Foundation. N.M. receives funding from the Francis Crick Institute, which receives its core funding from Cancer Research UK (grant number CC2186), the UK Medical Research Council (grant number CC2186) and the Wellcome Trust (grant number CC2186), which supported the research of I.R.P., J.C.R., C.C., P.K. and N.M., and additional grant funding from the Biotechnology and Biological Sciences Research Council (BB/Y00311X/1) which supported the research of C.C. and V.H.. N.M. also has funding from a UKRI-funded ERC Starting Grant (EP/Y009967/1), an EMBO Young Investigator Award and a Lister Institute Research Prize Fellowship from the Lister Institute of Preventive Medicine.

## Author Contributions

I.R.P.: Conceptualization, Methodology, Validation, Formal analysis, Investigation, Data curation, Writing — review & editing, Visualization. J.C.R.: Conceptualization, Methodology, Validation, Formal analysis, Investigation, Resources, Data curation, Writing — review & editing, Visualization. V.H.: Validation, Investigation. C.C.: Validation, Investigation. P.K.: Validation, Investigation. Q.T.: J.Z.: Formal analysis, Investigation, Data curation, Investigation, Visualization Resources. A.D.: Investigation. H.W.: Investigation, Resources. N.M.: Conceptualization, Methodology, Writing — original draft, Writing — review & editing, Visualization, Supervision, Project administration, Funding acquisition.

## Competing Interests

N.M. is an inventor on patent numbers PCT/GB2019/052670 and PCT/GB2019/052668 owned by Cambridge Enterprise. All other authors declare no competing interests.

## Extended Data Figure Legends

**Extended Data Fig. 1 | Cell type emergence during human gastruloid formation. a**, Maximum-intensity projections of brightfield and fluorescence images showing endogenous fluorescent reporters in human gastruloids used for single-cell RNA sequencing across developmental timepoints and cell lines. Scale bars, 200 μm. **b,** Dot plot showing selected marker gene expression across all annotated clusters in the full human gastruloid transcriptomics dataset. **c,** Schematic flow maps indicating how gastruloids from different lines (RUES2-GLR, top; H9-SBR, bottom) change cell state proportions over time (24 to 72h). Black lines indicate putative relationships between cell states according to our understanding of developmental biology. Circles represent cell types present in gastruloids. Vertical lines indicate the relative proportion of cells in a given state at any timepoint. Grey ribbons indicate putative cell flow between these states. Chi, CHIR99021; PT, pretreatment; h, hours; NMP, neuromesodermal progenitor; NS, NutriStem; ROCKi, ROCK inhibitor; LPM, lateral plate mesoderm; NMPs, neuromesodermal progenitors; PSM, presomitic mesoderm.

**Extended Data Fig. 2 | Modulation of Nodal signalling pathway can invert the aPS/pPS bias across human PSC lines. a,** Schematic of the gastruloid protocol with or without perturbation of Nodal signalling from −24 to 0 h using ActA (12 ng/ml) to promote signalling or SB43 (10 µM) to inhibit signalling. **b,** Maximum-intensity projections of confocal images of 72 h gastruloids generated from H9-SBR ESCs under standard gastruloid culture conditions (top) or following promotion of Nodal signalling by pretreatment with 3 µM Chi and 12 ng/ml ActA (bottom). Scale bar, 100 µm. **c,** Representative brightfield (left) and maximum-intensity projections of confocal images (right) of 72 h gastruloids generated from H1 ESCs under different pretreatment conditions. Scale bar, 100 µm. **d,e,** Assessment of the impact of culture and differentiation conditions on cell type composition in gastruloids generated from H9-SBR **(d)** and H1 **(e)** ESCs. Conditions tested include oxygen levels during pluripotent stem cell maintenance and gastruloid culture (hypoxia, 5% O₂; normoxia, 20% O₂) and different concentrations of Chi during pretreatment (−24 to 0 h). Scale bars, 100 µm (brightfield) and 20 µm (immunofluorescence) in **d**, and 100 µm in **e**. Chi, CHIR99021; h, hours; SB43, SB431542; PT, pretreatment; O₂, oxygen; ActA, Activin A; ESC, embryonic stem cell; PSC, pluripotent stem cell.

**Extended Data Fig. 3 | Clonal variation across human gastruloids. a,** Brightfield images of 72h gastruloids generated from H9 hESCs (bulk population; pretreatment: 3 µM Chi; 2 µM Chi at aggregation). Representative images from three independent experiments (N1–3) are shown. Scale bar, 200 µm. **b**, Schematic outlining the pipeline used to isolate H9 hESCs by flow cytometric single-cell sorting into 96-well plates, followed by clonal expansion and gastruloid formation. **c,** Brightfield images of 72h gastruloids generated from H9 clones (pretreatment: 3 µM Chi; 2 µM Chi at aggregation). Scale bar, 200 µm. **d,** Quantification of the aspect ratios of 72h gastruloids generated from H9 clones and the H9 bulk population (pretreatment: 3 µM Chi; 2 µM Chi at aggregation). Box plots show individual experiments for each clone; the midline represents the mean, boxes represent the interquartile range, and whiskers represent min-to-max values. **e,** Maximum-projection immunofluorescence images of whole-mount 72h gastruloids generated from H9 clones. Scale bar, 200 µm. **f,** Karyotyping of H9 hESCs (bulk population) and H9 clones using low-pass whole-genome sequencing (see Methods). Graphs show the log2 ratio of reads mapping to each genomic locus relative to the average number of reads mapping to all other comparable loci. Ratios greater than 0 indicate an increase in copy number in the corresponding region. Black dots represent individual values and coloured bars represent the consensus. h, hours; Chi, CHIR99021; TBXT, Brachyury; clone, monoclonal cell line.

**Extended Data Fig. 4 | Reference mapping against a published human embryo scRNA-seq dataset. a,** UMAP of reference dataset as published in Jiang et al., 2026, colour-coded by annotated cell type. **b**, Projection of human gastruloid cells onto the embryo dataset, colour-coded by gastruloid cell type. **c,** Heatmap of cell allocation following label transfer comparison of human gastruloid cells onto the human embryo scRNA-seq dataset. The accessory heatmaps show the proportion of annotated gastruloid cell types over gastruloid timepoints (bottom) and the proportion of annotated embryo cell types across embryonic timepoints (right). **d,** UMAP of human embryo dataset colour-coded by embryonic stage. **e-f,** UMAP plot of the human embryo dataset processed by ESFS^57^, colour-coded by cell type (**e**) or embryonic stage (**f**). Colour schemes use legends from panels (a) and (d). **g-h,** *In silico* staging of human gastruloid cells by cell allocation after label transfer of the human gastruloid cells (g) or correlation of pseudobulked reads by gastruloid timepoint against human embryo stages (h). **i,** Plots of the human embryo reference dataset colour-coded by annotated cell type (top). The rectangles show an augmented view of the region occupied by the paraxial mesoderm and presomitic mesoderm cell types (bottom). CS, Carnegie Stage; ant, Anterior; post. Posterior; pMN, posterior Motor Neuron; prec., precursor; prog., progenitor; NC, Neural Crest; PGC, Primordial Germ Cell; ecto., ectoderm; Tri./Oti.placode, Trigeminal/Otic placode; Oti/Len placode, Olfactory/Lens placode; NMP, Neuromesodermal Progenitor; PSM, Presomitic Mesoderm; meso, mesoderm; deriv, derivative; mesench., mesenchyme; LPM, Lateral Plate Mesoderm; LPS, Late Primitive Streak; YS, Yolk Sac; Def, Definitive; DF, Determination Front; Pharyn., Pharyngeal; VE, Visceral Endoderm; epi, epithelium; endo, endoderm; CTB, cytotrophoblast; EVT, extra-villous trophoblast; Pr, Primitive.

**Extended Data Fig. 5 | A combined human embryonic reference atlas. a,** Number of cell types across embryonic stages and dataset of origin. **b**, Cell type composition across embryonic stage. **c**, UMAP of the combined atlas coloured by annotated cell type and split by embryonic stage and dataset of origin. CS, Carnegie Stage; PGC, Primordial Germ Cell; PSM, Presomitic Mesoderm; pMN, posterior Motor Neuron; NMP, Neuromesodermal Progenitor.

**Extended Data Fig. 6 | Reference mapping against the combined human embryo dataset. a,** Projection of human gastruloid cells onto the reference dataset UMAP, coloured by predicted cell type after label transfer. **b**, Heatmap of label transfer allocation. The accessory heatmaps show the proportion of annotated gastruloid cell types over gastruloid timepoints (top) and the proportion of annotated embryo cell types across embryonic timepoints (right). **c-d**, UMAP of gastruloid projected cells, coloured by gastruloid timepoint (**c**) and predicted embryo stage after label transfer (**d).** CS, Carnegie Stage; PGC, Primordial Germ Cell; PSM, Presomitic Mesoderm; pMN, posterior Motor Neuron; NMP, Neuromesodermal Progenitor.

**Extended Data Fig. 7 | Primate gastruloid characterisation and embryonic reference mapping. a,** Representative brightfield images of human and non-human primate pluripotent stem cells maintained in NutriStem (NS) or universal primate pluripotent stem cell (UPPS) medium. **b,** Morphometric analysis of gastruloids based on brightfield images. Each data point represents an individual gastruloid. Statistical significance was assessed using linear mixed-effects models fitted to log-transformed measurements by restricted maximum likelihood (REML), accounting for experimental batch and time-point-specific variability, followed by two-sided contrasts with Šídák correction for multiple comparisons. **c,** Max projected images and single confocal sections of whole-mount immunocytochemistry of iFCI023CL7 and iPv2.8 gastruloids at 72 h. Scale bars, 20 μm. **d,** Expression dotplot of selected markers across clusters in the macaque gastruloid dataset. **e,** Allocation heatmap of macaque gastruloid cell types against the annotated macaque embryo cell types. **f,** Correlation heatmap of pseudobulked normalised counts between macaque gastruloid timepoints and macaque embryo reference stages. CS, Carnegie Stage; NMP, Neuromesodermal Progenitor; meso., mesoderm; endo., endoderm; Chi, CHIR99021; E6, Essential 6 medium; ESC, embryonic stem cell; iPSC, induced pluripotent stem cell; NS, NutriStem; UPPS, universal primate pluripotent stem cell medium; PT, pre-treatment; T, treatment. ns, not significant; *P < 0.05; **P < 0.01; ***P < 0.001; ****P < 0.0001.

**Extended Data Fig. 8 | Identification and characterization of endothelial progenitors in human and macaque gastruloids. a,** Expression of endothelial markers across the identified cell clusters in the human and macaque gastruloid datasets. **b,** Quantification of endothelial progenitors and endothelial cells across cell lines and timepoints. **c,** Single confocal sections of whole-mount immunocytochemistry of RUES2-GLR and iRh24.4 gastruloids from 24 to 96 h, showing the temporal emergence of endothelial progenitor markers. Scalebars, 20 µm. Dotted box indicates inset zoom-in. **d,** Single confocal sections of HUVECs and maximum-projection images and single confocal sections of whole-mount immunocytochemistry of RUES2-GLR gastruloids at 96 h stained for endothelial cell markers. Scale bars, 20 μm. **e,** Human and macaque gastruloid UMAPs showing the distribution of endothelial progenitor gene expression signature scores across cell lines and developmental timepoints. **f,** Max projected images and single confocal sections of whole-mount immunocytochemistry of H9-SBR gastruloids at 96h following exposure from −24 to 0 h to Chi alone, as in the standard gastruloid protocol, or Chi combined with the Nodal pathway activator Activin A (ActA). Scale bars, 20 μm. **g,** Quantification of CD34 immunostaining in 96h gastruloids following exposure from −24 to 0 h to Chi alone or Chi combined with ActA. CD34-positive volume is expressed as a percentage of the total Hoechst-positive volume. Data are presented as median bars with interquartile range (IQR) error bars, with individual data points representing individual gastruloids. Statistical significance was assessed using unpaired Mann–Whitney U-test. **h,** Relationship between expression and cell abundance for the KDR^+^CD34^+^ endothelial progenitor population in human and macaque gastruloids, showing the thresholds used to identify this population (vertical dotted lines). ActA, Activin A; Chi, CHIR99021; HUVEC, human umbilical vein endothelial cell; IQR, interquartile range; ns, not significant.; *, P < 0.05; **, P < 0.01; ***, P < 0.001; ****, P < 0.0001.

**Extended Data Fig. 9 | CellChat analysis of endoderm–endothelium signalling in human and macaque gastruloids.** (**a-d**), CellChat analysis showing statistically significant ligand–receptor interactions between endodermal and endothelial populations in human (**a**,**b**) and macaque (**c**,**d**) gastruloids, grouped by signalling pathway. **a,c,** Signalling from endothelial progenitors to endodermal populations in human (**a**) and macaque (**c**) gastruloids. **b,d,** Signalling from endodermal populations to endothelial progenitors in human (**b**) and macaque (**d**) gastruloids.

**Extended Data Fig. 10 | Modulation of VEGF and FGF signalling during endothelial development in primate gastruloids. a,** Schematic of the protocol used to perturb VEGF and FGF signalling during gastruloid development. Pathway modulators were added from 48 to 96h. **b,** Representative brightfield images of gastruloids at 96h following different treatment regimes. Scale bars, 100 μm. **c,** Max projected images and single confocal sections of whole-mount immunocytochemistry of iRh24.4 gastruloids at 96h following different treatment regimes between 48 and 96h post-aggregation. Scale bars, 20 μm. **d,** Marker-positive volume expressed as a percentage of the total Hoechst-positive volume. Data are presented as median bars with interquartile range (IQR) error bars, with individual data points representing individual gastruloids. **e,** Max projected images and single confocal sections of whole-mount immunocytochemistry of H9-SBR gastruloids at 96h following treatment from 48 to 96h. Scale bars, 20 μm. **f,** Corresponding quantification of KDR and CD34 immunostaining in H9-SBR gastruloids. Marker-positive volume is expressed as a percentage of the total Hoechst-positive volume. Barchart data are presented as median bars with interquartile range (IQR) error bars, with individual points representing individual gastruloid values. Statistical significance in **d,f** was assessed using unpaired Mann–Whitney U-test. **g,** Max projected images of whole-mount immunocytochemistry of H9-SBR gastruloids at 144h cultured in E6 medium alone or supplemented with VEGF121 and FGF2 between 48 and 72h after aggregation. **h** Schematic of the flow cytometry-based cell sorting strategy for the endothelial tube formation assay. **i,** Endothelial tube formation assay using CD34⁻ and CD34⁺ cells isolated from 144 h iRh34.2 gastruloids, showing brightfield images (top) and maximum-intensity projections of confocal immunofluorescence images (bottom). Scale bars, 100 μm (brightfield) and 20 μm (immunofluorescence). Dotted lines indicate the overall shape of the gastruloid. DMSO, dimethyl sulfoxide; FGF2, fibroblast growth factor 2; h, hours; IQR, interquartile range; VEGF, vascular endothelial growth factor; VEGFRi, VEGF receptor inhibitor (SU5416); ns, not significant; *, P < 0.05; **, P < 0.01; ***, P < 0.001; ****, P < 0.0001.

## Supplementary Information

**Supplementary Video 1 | Live imaging of H9-SBR gastruloid development.**

Live-cell imaging of gastruloids generated from the H9-SBR human pluripotent stem cell line, carrying the T–H2B–eGFP and SOX2–H2B–tdTomato reporters, from 0 to 96hof development. Bright-field and fluorescence channels show gastruloid morphogenesis and reporter dynamics over time (n = 6 gastruloids). Scale bar, 100 μm.

**Supplementary Video 2 | Live imaging of H9 gastruloid development.**

Live-cell bright-field imaging of gastruloids generated from the H9 human pluripotent stem cell line from 0 to 96h of development (n = 6 gastruloids). Scale bar, 200 μm.

**Supplementary Video 3 | Live imaging of iRh24.4 gastruloid development.**

Live-cell bright-field imaging of gastruloids generated from the iRh24.4 rhesus macaque pluripotent stem cell line from 0 to 96h of development. Scale bar, 100 μm.

**Supplementary Video 4 | Live imaging of iPv2.8 gastruloid development.**

Live-cell bright-field imaging of gastruloids generated from the iPv2.8 baboon pluripotent stem cell line from 0 to 96h of development. Scale bar, 100 μm.

**Supplementary Table 1 | Culture conditions for primate gastruloid generation.**

CHIR99021 concentrations, oxygen conditions (hypoxia or normoxia), passaging methods and duration of culture before aggregation for each pluripotent stem cell line used to generate gastruloids in this study.

**Supplementary Table 2 | Statistical analysis of KDR, FOXA2 and CD34 volumetric measurements following signalling perturbations.**

Statistical analyses of KDR⁺, FOXA2⁺ and CD34⁺ volumes quantified from microscopy images of gastruloids following Nodal pathway activation or perturbation of selected signalling pathways implicated in endothelial cell specification.

**Supplementary Table 3 | Antibodies used in this study.**

List of primary and secondary antibodies used in this study.

**Supplementary Table 4 | Immunofluorescence protocols and image acquisition parameters.**

Details of immunofluorescence protocol variations and image acquisition settings for fixed and live gastruloid imaging.

**Supplementary Table 5 | Correspondence between cell type annotations in gastruloid and in vivo datasets.**

Unified cell type annotations across primate gastruloid and embryonic single-cell transcriptomic datasets.

